## Supplementary Information for "Perturbation-specific gene prioritization improves effect detection and representation learning for heterogeneous CRISPR screens"

- **Supplementary Figures** **7**
- **Supplementary Tables** **13**
- **References** **31**

### Supplementary Notes

#### Supplementary Note 1: pertscan FDR calibration

We test each perturbation separately within a cell type, experimental condition or other analysis group (stratum $s$). The index $k$ identifies one perturbation in one such group, so the same target tested in two groups contributes two tests. The Methods standardize its observed distance $\Delta_k$ to a $z$-score (equation (3)) and state that FDR is estimated by comparing null and observed exceedances. This note gives the explicit estimator and the $q$-value derivation. All quantities are computed separately within each stratum $s$. Let $\mathcal{K}_s$ be its set of eligible perturbations, with $K_s = |\mathcal{K}_s|$. For each candidate threshold $\delta$, the estimated false discovery rate, as in significance analysis of microarrays (SAM)[1], is

$$\widehat{\mathrm{FDR}}(\delta) = \frac{B^{-1}\displaystyle\sum_{b=1}^{B}\sum_{k\in\mathcal{K}_s} \mathbf{1}\{z_k^{(b)} \geq \delta\}}{\max\Big(\displaystyle\sum_{k\in\mathcal{K}_s} \mathbf{1}\{z_k \geq \delta\},\ 1\Big)}. \tag{S1}$$

The numerator averages, over the $B$ permutations, the total number of null $z$-scores exceeding $\delta$, and the denominator counts the number of observed $z$-scores exceeding $\delta$, floored at 1. The numerator sums over all perturbations in $\mathcal{K}_s$, including any whose null hypothesis is false, so the numerator estimates $K_s\,\mathbb{P}(z^{(b)} \geq \delta)$ and not $|\mathcal{K}_{0,s}|\,\mathbb{P}(z^{(b)} \geq \delta)$, with $\mathcal{K}_{0,s} \subseteq \mathcal{K}_s$ the set of perturbations with a true null hypothesis in that stratum.

Perturbation-specific $q$-values[2] are obtained as the running minimum of $\widehat{\mathrm{FDR}}$ over the observed score grid $\mathcal{Z}_s = \{z_k\}_{k\in\mathcal{K}_s}$, truncated to $[0, 1]$:

$$q_k = \min\Big(1,\ \min_{\delta\in\mathcal{Z}_s,\,\delta\leq z_k} \widehat{\mathrm{FDR}}(\delta)\Big). \tag{S2}$$

The inner minimum is taken only over the observed $z$-scores, since $\widehat{\mathrm{FDR}}$ is evaluated only at these points. The numerator is not pseudocount-corrected, so $\widehat{\mathrm{FDR}}(\delta)$ attains zero when no null statistic in any permutation reaches $\delta$.

**Comparison with multiple-testing correction of individual permutation $p$-values.** An alternative approach computes a separate permutation $p$-value for each perturbation, $p_k = (1 + \#\{b : \Delta_k^{(b)} \geq \Delta_k\})/(B + 1)$, and then applies Benjamini–Hochberg or similar correction across the $K_s$ eligible perturbations in the stratum. The resolution of each $p$-value is limited to $1/(B+1)$. With $B = 999$ permutations per perturbation, the smallest attainable $p$-value is $10^{-3}$, which, after correction for $\sim$2,000 tests, cannot reach significance for a single hit. Increasing $B$ to $\sim$40,000 would resolve this but at substantial computational cost. SAM-style pooling instead combines $BK_s$ null statistics, one per perturbation in each permutation, to improve tail-count resolution. These statistics share controls and permutations and are not independent Monte Carlo samples. We used 999 joint permutations.

**Comparison with the E-test at the same number of negative-control calls.** At $q < 0.05$, pertscan called more true-negative perturbations than the E-test in three of the four screens that offer such controls (main text). This is partly expected and a calibrated test making pertscan's 410 calls in Shi would call 0.9 true negatives, and one making the E-test's 185 calls 0.4 (Methods). Here we compared both tests at the same number $h$ of negative-control calls that the stricter test makes at nominal $q < 0.05$. We ranked the perturbations tested in each screen by each method's $q$-value and counted the calls before the $(h + 1)$-th negative control in the ranking. At this level, pertscan made 1.15–1.27 times as many calls as the E-test in all four screens (50 PCs as published), and 0.98–1.10 times as many as the E-test on 100 PCs, the matched number of features (main text; table). At both settings, pertscan's ranking placed more technically reproducible and biologically supported perturbations above this level. The calls that only pertscan made replicated in held-out cells (Methods) in 53–72% of the calls assessed, more often than those that only the E-test made and far more often than the true negatives (6–17%). Pertscan-only calls had medians of 1.5–8 Wilcoxon DEGs, against none for E-test-only calls, and in Shi 47–55% of them had a complex partner called by both tests, against 17–20%. In Replogle essential, where the E-test made only six or seven calls that were not also pertscan hits, 17–19% of pertscan's had a strong growth defect, against 6% of perturbations without a detected effect (main text). This level corresponded to $q = 0.028$–$0.078$ for pertscan and $q = 0.008$–$0.15$ for the E-test. In the semi-synthetic screens (set A), pertscan detected 62% of the planted perturbations before its first null call, against 15–23% for the E-test.

| | | All calls | | | Calls that only pertscan / only the E-test made | | | | | |
|---|---|---|---|---|---|---|---|---|---|---|
| E-test PCs | $h$ | pertscan | E-test | Ratio | Calls | Replicated | Complex partner | Growth defect | DEGs | Cells |
| *Shi* | | | | | | | | | | |
| 50 | 0 | 368 | 319 | 1.15 | 111 / 62 | 72% / 19% | 55% / 17% | – | 8 / 0 | 133 / 171 |
| 100 | 0 | 368 | 347 | 1.06 | 78 / 57 | 68% / 17% | 47% / 20% | – | 8 / 0 | 130 / 184 |
| *Frangieh* | | | | | | | | | | |
| 50 | 2 | 127 | 100 | 1.27 | 36 / 9 | 71% / 5 of 9 | – | – | 1.5 / 0 | 134 / 208 |
| 100 | 3 | 128 | 130 | 0.98 | 21 / 23 | 56% / 32% | – | – | 2 / 0 | 123 / 174 |
| *Replogle essential* | | | | | | | | | | |
| 50 | 2 | 1,475 | 1,287 | 1.15 | 194 / 6 | 62% / 1 of 2 | – | 19% / 1 of 2 | 2 / 0 | 122 / 63 |
| 100 | 2 | 1,475 | 1,343 | 1.10 | 139 / 7 | 53% / 1 of 3 | – | 17% / 1 of 3 | 2 / 0 | 121 / 71 |
| *Replogle genome-wide* | | | | | | | | | | |
| 50 | 12 | 4,176 | 3,563 | 1.17 | 870 / 257 | – | – | – | – | – |

**Calls without a significant single gene.** Out of all pertscan calls at $q < 0.05$, 84 of 409 in Shi (21%), 47 of 133 in Frangieh (35%) and 66 of 1,446 in Replogle essential (5%) had no gene that passed per-gene Wilcoxon test (BH $q < 0.05$). These calls with the weakest gene-level perturbation signature still replicated in held-out cells far more often than true-negative perturbations: 25 of 75 scored calls in Shi (33%), 20 of 36 in Frangieh (56%) and 22 of 43 in Replogle essential (51%), against 84%, 94% and 97% of the calls with at least one such gene and 6%, 17% and 9% of the true-negative perturbations.

#### Supplementary Note 2: gpAE training algorithm

Algorithm 1 gives the pseudocode of gpAE as used for all main results, a single training stage, and of the optional refinement (Supplementary Fig. 3). gpAE–CRPS and gpAE–NB follow the same algorithm and differ in the decoder and its loss (hurdle–CRPS scoring rule versus NB likelihood), the latent model (point code with an $\ell_2$ penalty versus VAE), depth conditioning, training settings (learning rate, dropout) and classifier-input scaling (Methods). gpAE–NB is trained on raw counts and gpAE–CRPS on log-normalized expression $x_c$, and all Welch tests use $x_c$.

**Gene weights before training.** For each perturbation $k$, weighted Welch tests compare the guide-labeled cells $\mathcal{U}_k$ with the stratum-matched controls $\mathcal{N}_k$ (Methods). Each guide-labeled cell is weighted by a sigmoid of the standardized rank $u_{c,k}$ of its guide UMI count within its perturbation, centered and scaled by the median $\tilde{u}$ and standard deviation $s_u$ of $u$ over all training cells, and controls have weight 1. This guide weighting is optional. Without guide counts (Frangieh, Replogle), all guide-labeled cells receive the same weight, and the test reduces to an unweighted Welch test. The Hill transform, the budget cap for each perturbation and the maximum across perturbations convert the $p$-values into one weight per gene, which stays fixed during training. During training, guide-labeled cells from each perturbation are oversampled 1- to 5-fold according to the rank of a specificity score that grows with the perturbation's total excess weight and with its concentration on few genes. Controls are not oversampled.

**After training.** Perturbation-specific nnNU classifiers on the latent codes give out-of-fold pseudo-posteriors for guide-labeled cells and controls. They are derived from expression alone. They weight both arms of the gene-level Welch tests of gpAE–Welch, so guide-labeled cells and controls are weighted by the same classifier.

**Optional refinement.** The pseudo-posteriors replace the guide weights, the gene weights and sampling boosts are re-estimated, and training continues. The schedule keeps the total number of training steps $T$. An initial stage of $T_0$ steps is followed by three continuations of $T_c$ steps each, $T = T_0 + 3T_c$ with $T_0 \approx 0.375\,T_c$ (on Shi, $3{,}000 + 3 \times 8{,}000 = 27{,}000$ steps; Methods). Each continuation resumes from the current parameters with a new optimizer state, and the pseudo-posteriors used for continuation $t$ come from the model at the end of the preceding training segment, and the final model is then encoded. No main result uses refinement. At equal training steps, it was neutral in simulations with 70% responding cells and on Shi, helped gpAE–CRPS in simulations with 40% responding cells and lowered $\ell_2$ AUPRC on Frangieh (Supplementary Fig. 3).

**Algorithm 1** gpAE training: single stage, with optional refinement

**Require: Data:** log-normalized expression $x_c \in \mathbb{R}^G$ for $N$ training cells and $G$ retained genes (and raw counts for gpAE–NB); $K$ eligible perturbations counted across strata. Perturbation $k$ in stratum $s$ has $n_k \geq 76$ guide-assigned cells in $\mathcal{U}_k$ and $n_{0,s}$ matched controls in $\mathcal{N}_k$; optional guide scores $u_{c,k}$.

**Require: Gene weighting:** saturation $W_{\max} = 10^3$; midpoint $\lambda_{1/2} = -\log_{10}(\alpha_{\text{gene}}/G)$ with $\alpha_{\text{gene}} = \min(0.05,\, 1/\bar{K})$, where $\bar{K}$ is the mean of $K_s$ across strata; Hill coefficient $n_{\text{H}} = \text{round}(4 + \log_{10} K)$; per-perturbation cap $B_{\max} = 100\,(W_{\max} - 1)$.

**Require: Classifiers:** 3 folds; class-prior grid from $\hat{\gamma}^{\text{start}} = 0.9$ in steps of $\Delta\hat{\gamma} = 0.05$; control target 0.15.

**Require: Training:** $T$ steps (Methods); refinement: $T = T_0 + 3T_c$.

---

1: **function** $\textsc{GeneWeights}(\omega)$ ▷ $\omega_{c,k}$: weight of cell $c$ for perturbation $k$
2: **for** each perturbation $k$ **do**
3: $p_j^{(k)} \leftarrow$ weighted Welch test of $\mathcal{U}_k$ vs. $\mathcal{N}_k$, cell weights $\omega_{c,k}$ (Methods)
4: $w_j^{(k)} \leftarrow 1 + (W_{\max} - 1)\,\lambda_j^{n_{\text{H}}}/(\lambda_{1/2}^{n_{\text{H}}} + \lambda_j^{n_{\text{H}}}),\ \ \lambda_j = -\log_{10} p_j^{(k)}$
5: $E_k \leftarrow \sum_j (w_j^{(k)} - 1)$; **if** $E_k > B_{\max}$: $w_j^{(k)} \leftarrow 1 + (w_j^{(k)} - 1)\,B_{\max}/E_k$, $E_k \leftarrow B_{\max}$
6: $\text{spec}_k \leftarrow E_k\ \text{Gini}\big(\{w_j^{(k)} : w_j^{(k)} > 1\}\big)$
7: **end for**
8: $\tilde{w}_j \leftarrow \max_k w_j^{(k)}$ for every gene $j$
9: $b_k \leftarrow 1 + 4\,(r_k - 1)/(K - 1)$, with $r_k$ the rank of $\text{spec}_k$ (1 = lowest); controls: $b = 1$
10: **return** $(\tilde{w}, b)$
11: **end function**
12: **function** $\textsc{Train}(\tilde{w}, b, S)$
13: $S$ Adam steps, new optimizer state, loss weighted by $\tilde{w}$ (Methods); batches draw (stratum, perturbation) categories, controls included, with probability $\propto \text{size} \times b$
14: **end function**
15: **function** $\textsc{PseudoPosteriors}(\,)$
16: $h_c \leftarrow \text{Enc}(x_c)$ (gpAE–NB: posterior means, scaled to a mean per-dimension s.d. of 0.03)
17: **for** each perturbation $k$, $\mathcal{U}_k \cup \mathcal{N}_k$ split into three folds stratified by arm **do**
18: $\hat{\gamma}_k \leftarrow$ first $\gamma \in \{\hat{\gamma}^{\text{start}}, \hat{\gamma}^{\text{start}} - \Delta\hat{\gamma}, \ldots\}$ at which $f_k$, trained under nnNU risk on folds 2 and 3, gives the fold-1 controls a mean $\sigma(f_k(h_c)) \leq 0.15$
19: $g_{c,k} \leftarrow$ out-of-fold logits (fold 1: this classifier; fold $f \geq 2$: trained at $\hat{\gamma}_k$ on the others)
20: $\tilde{p}_{c,k} \leftarrow \sigma(g_{c,k})$ for $c \in \mathcal{U}_k \cup \mathcal{N}_k$
21: **end for**
22: **return** $\tilde{p}$
23: **end function**

---

24: $\omega_{c,k} \leftarrow \sigma\big((u_{c,k} - \tilde{u})/s_u\big)$ for $c \in \mathcal{U}_k$, with $\tilde{u}$, $s_u$ the median and s.d. of $u$ over all training cells (equal weights without guide counts); $\omega_{c,k} \leftarrow 1$ for $c \in \mathcal{N}_k$
25: $(\tilde{w}, b) \leftarrow \textsc{GeneWeights}(\omega)$ ▷ once, before training
26: $\textsc{Train}(\tilde{w}, b, T)$ ▷ single stage; $\tilde{w}$, $b$ fixed
27: $\tilde{p} \leftarrow \textsc{PseudoPosteriors}(\,)$
28: gpAE–Welch: weighted Welch tests of $\mathcal{U}_k$ vs. $\mathcal{N}_k$ with weights $\tilde{p}_{c,k}$ on both arms
29: **Output:** encoder–decoder, latent codes $h_c$, $\tilde{w}$, $\tilde{p}$ and gpAE–Welch $p$-values
*— Optional refinement, in place of lines 26–29; not used for the main results —*
30: $\textsc{Train}(\tilde{w}, b, T_0)$
31: **for** $t = 1, 2, 3$ **do**
32: $\tilde{p} \leftarrow \textsc{PseudoPosteriors}(\,)$; $(\tilde{w}, b) \leftarrow \textsc{GeneWeights}(\tilde{p})$; $\textsc{Train}(\tilde{w}, b, T_c)$
33: **end for**
34: Encode the final model: $h_c \leftarrow \text{Enc}(x_c)$; $\tilde{p}$ and gpAE–Welch $p$-values are those of $t = 3$

#### Supplementary Note 3: Equivalence of the weighted variance to the unbiased importance-weight estimator

The weighted variance $s_{j,A}^2$ in equation (4) of the Methods is the unbiased importance-weight estimator of the population variance. Kirchner[3] distinguishes two settings for weighted averages: Case I, in which all observations share the same underlying uncertainty but some are more important than others (importance weights), and Case II, in which observations have unequal uncertainties and weights are chosen inversely proportional to variance (inverse-variance weights). The pseudo-posterior weights $\omega_{c,k} = \tilde{p}_{c,k}$ express the relative importance of each cell and not its measurement precision, placing the estimator in Case I. We show below that our formula coincides with the unbiased Case I estimator derived by Kirchner[3] using an effective-sample-size correction within the framework of Bevington and Robinson[4]. Fix a perturbation $k$ in stratum $s$, a gene $j$ and an arm $A \in \{\mathcal{U}_k, \mathcal{N}_k\}$. Its size is $n = n_k$ for guide-assigned cells and $n = n_{0,s}$ for controls. Write

$$W = \sum_{c \in A} \omega_{c,k}\,, \qquad W_2 = \sum_{c \in A} \omega_{c,k}^2\,, \qquad \mu_\omega = \frac{\sum_{c \in A} \omega_{c,k}\, x_{c,j}}{W}\,, \qquad S = \sum_{c \in A} \omega_{c,k}\, (x_{c,j} - \mu_\omega)^2\,. \tag{S3}$$

The estimator in equation (4) reads

$$s^2 = \frac{S}{W - W_2/W}\,. \tag{S4}$$

The unbiased Case I estimator[3] replaces $n$ with the effective sample size $n_{\text{eff}} = W^2/W_2$ and applies Bessel's correction as $n_{\text{eff}}/(n_{\text{eff}} - 1)$:

$$s_{\text{K}}^2 = \frac{n_{\text{eff}}}{n_{\text{eff}} - 1} \cdot \frac{S}{W} = \frac{W^2/(W^2 - W_2) \cdot S}{W} = \frac{S\,W}{W^2 - W_2}\,. \tag{S5}$$

Rewriting equation (S4): $W - W_2/W = (W^2 - W_2)/W$, so

$$s^2 = \frac{S}{(W^2 - W_2)/W} = \frac{S\,W}{W^2 - W_2} = s_{\text{K}}^2\,. \tag{S6}$$

The two expressions coincide.

*Unweighted limit.* When all weights equal a constant $\omega$, we have $W = n\omega$, $W_2 = n\omega^2$, $W - W_2/W = \omega(n - 1)$ and $S = \omega \sum_c (x_{c,j} - \bar{x}_j)^2$, so $s^2 = \sum_c (x_{c,j} - \bar{x}_j)^2/(n - 1)$, recovering the standard sample variance with Bessel's correction.

*Scope.* Unbiasedness holds for weights that are fixed and independent of the outcome. The pseudo-posteriors are estimated from the same expression data, so this condition is met only approximately. As stated in the Methods, the resulting $p$-values are used for ranking and prioritization, and thresholded claims are calibrated against an empirical null.

### Supplementary Figures

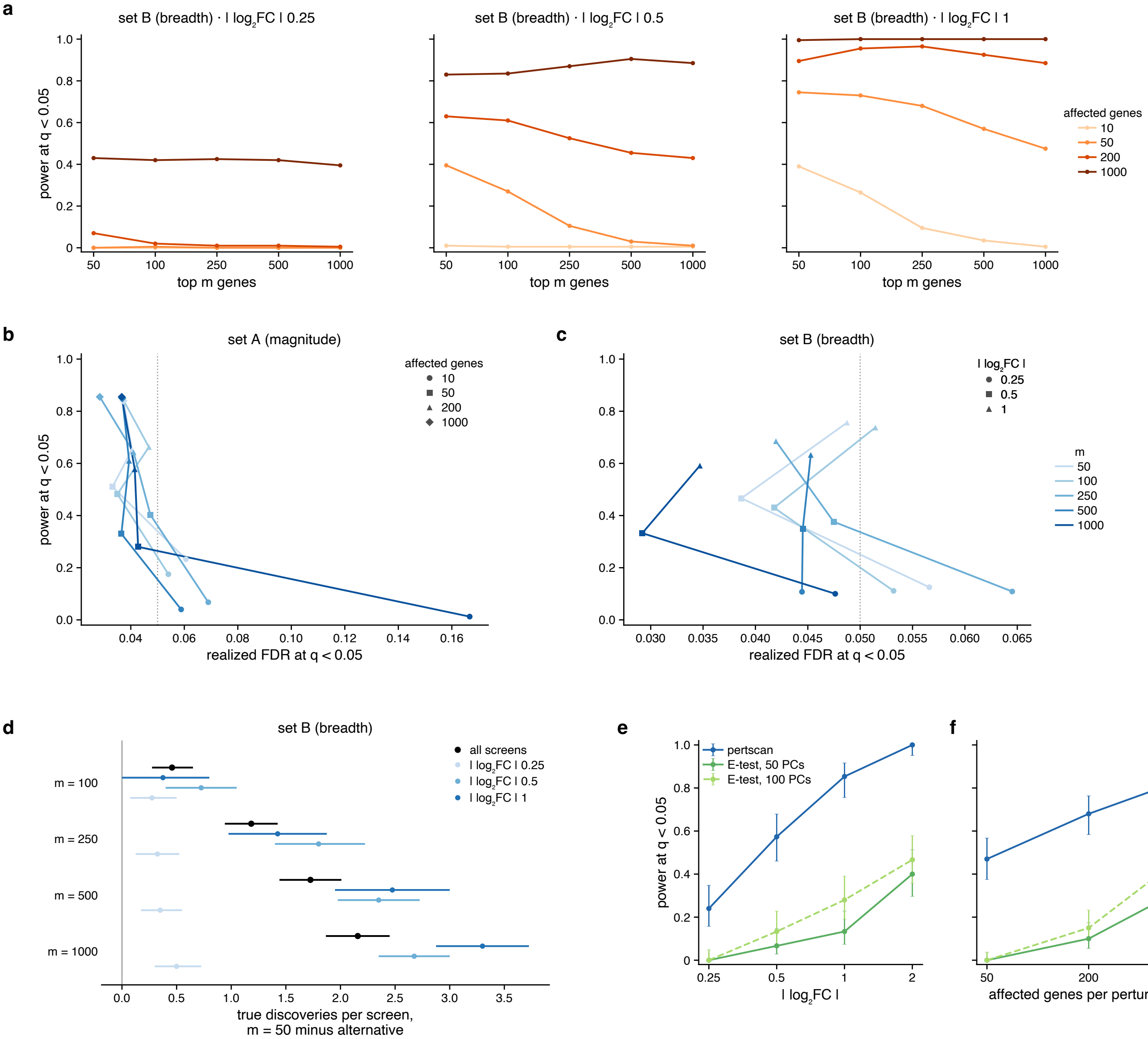

**Supplementary Fig. 1. Choice of the feature-set size $m$ in pertscan, and the E-test at 50 and 100 principal components.** Semi-synthetic screens contain null perturbations and 20 effect perturbations, four effect levels crossed with five sizes (25–500 cells; 70% of cells respond; Methods). **a**, Power at $q < 0.05$ against $m$ in set B, by $|\log_2 \mathrm{FC}|$ (plots) and number of affected genes (lines); $n = 200$ effect perturbations per point. **b**,**c**, Power against realized FDR at $q < 0.05$ for each $m$ (line color) in set A (**b**; markers, affected genes) and set B (**c**; markers, $|\log_2 \mathrm{FC}|$). Realized FDR, share of calls on null perturbations, pooled over screens; dotted line, nominal 0.05. At $q < 0.05$, realized FDR exceeded 0.05 in 9 of the 35 combinations of setting and $m$ (at most 0.17, for 10 affected genes at $m = 1{,}000$, where power is about 0.01), each within sampling error (95% CIs contain 0.05). **d**, True discoveries per screen of set B at $m = 50$ minus at larger $m$, over all 120 screens (black) and per $|\log_2 \mathrm{FC}|$ (40 each); mean and 95% bootstrap CI over screens (20,000 resamples). Each screen was scored at every $m$, so the contrast is paired. **e**,**f**, Power at $q < 0.05$ of pertscan ($m = 100$) and of the scPerturb E-test on 50 or 100 principal components of all genes (10,000 permutations; Benjamini–Hochberg within each screen), by $|\log_2 \mathrm{FC}|$ (**e**; $n = 75$ effect perturbations per point) and by affected genes (**f**; $n = 100$), on 15 screens of set A (50, 200 or 1,000 affected genes, five each; Fig. 1c). Error bars, Wilson 95% CIs.

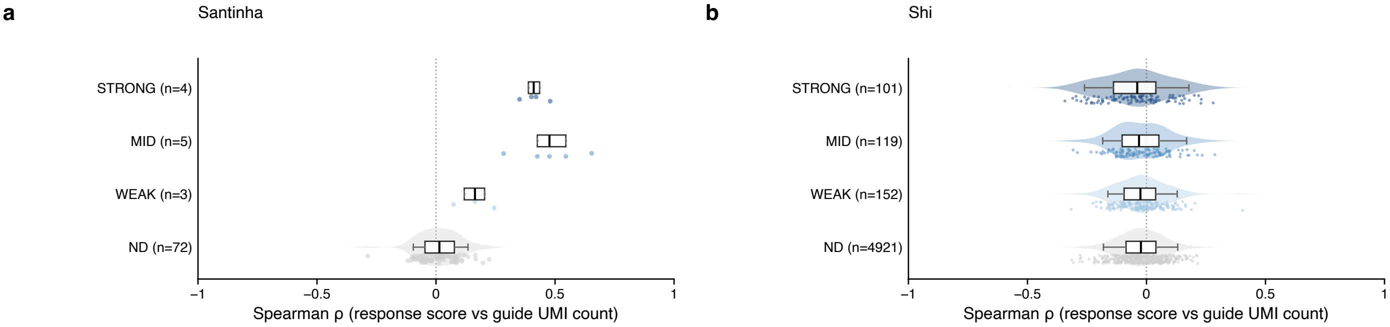

**Supplementary Fig. 2. Guide UMI counts track the per-cell response in Santinha but not in Shi.** For each perturbation tested within a cell type, Spearman $\rho$ between the cells' cross-fitted perturbation score and their guide UMI count, among its guide-labeled cells. Each cell is scored on the top 50 Welch genes from the other half of those cells and standardized by held-out controls (Methods). Guide UMI counts: Santinha, guide-RNA UMIs per cell; Shi, UMIs of the assigned guide. **a**, Santinha: the 12 arrayed-validated effects (four targets in three cell types), grouped by their number of Wilcoxon DEGs into strong ($\geq 50$; $n = 4$), mid (6–49; $n = 5$) and weak ($\leq 5$; $n = 3$) tiers (Supplementary Table 2), and the 72 tests with no reported effect (ND). **b**, Shi: perturbations detected by pertscan in the same tiers (strong, $n = 101$; mid, $n = 119$; weak, $n = 152$) and perturbations without a detected effect (ND, $n = 4{,}921$). Boxes, median and interquartile range; whiskers, 5th–95th percentiles; each point represents one perturbation in one cell type; shading, density (groups of at least 30 points); dotted line, $\rho = 0$.

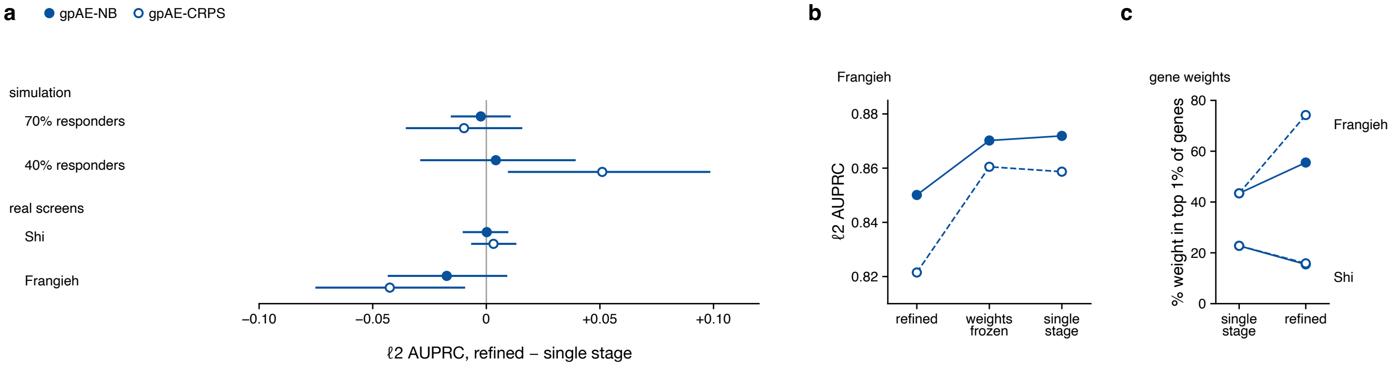

**Supplementary Fig. 3. The optional refinement loop.** **a**, Difference in $\ell_2$ AUPRC, refined minus single stage at equal training steps, for gpAE–NB (filled) and gpAE–CRPS (open); lines, 95% CIs. Simulations, scored against the planted labels: 70% responding cells (the ten screens of Fig. 3b,c; $t$ interval over screens) or 40% (three screens with $|\log_2 \mathrm{FC}|$ 0.75–2 in responding cells; paired bootstrap over perturbations, 10,000 resamples). Real screens, run with earlier settings (per-perturbation cap $B_{\max} = 50\,(W_{\max} - 1)$; single-stage values therefore differ slightly from Supplementary Tables 6 and 11): Shi (5,293 tests across cell types, 372 positive) and Frangieh (630 tests across conditions, 102 positive); paired bootstrap over perturbation tests (2,000 resamples). **b**, Frangieh, one seed: $\ell_2$ AUPRC of refinement, of the same schedule with the gene weights and boosts held at their first estimate (weights frozen), and of the single stage. **c**, Share of the excess gene weight ($\tilde{w}_j - 1$) held by the top 1% of genes for the single stage and after refinement, on Shi and Frangieh (runs of **a**; Frangieh, one seed). Refinement spreads the weights on Shi and concentrates them on interferon-response genes on Frangieh.

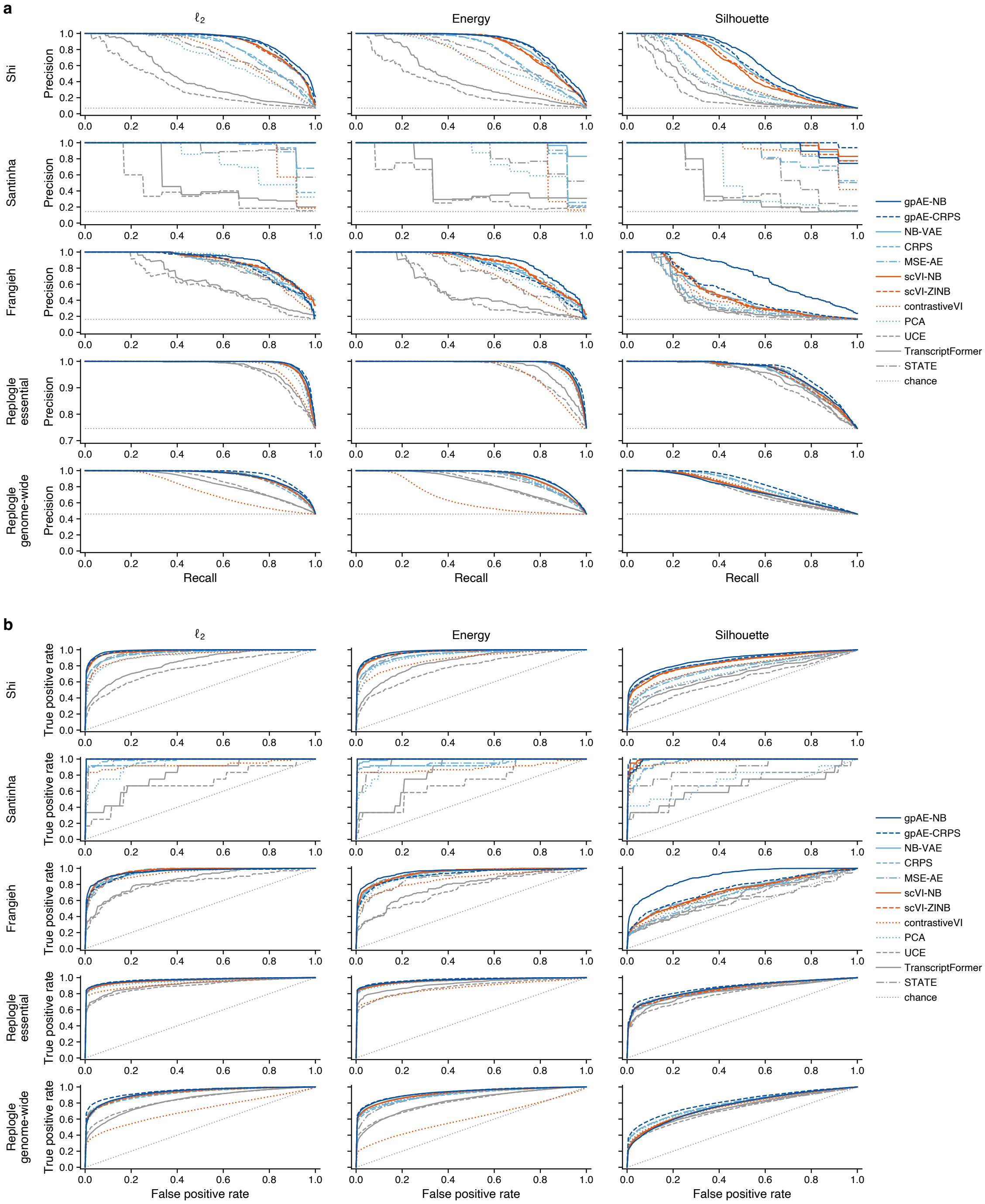

**Supplementary Fig. 4. Precision–recall and receiver-operating-characteristic curves of the latent-space benchmark on all five datasets.** **a**, Precision–recall curves and **b**, receiver-operating-characteristic (ROC) curves of the permutation-calibrated $\ell_2$ distance, energy distance and silhouette (columns) for all perturbations tested in Shi (5,293 tests, 372 positive), Santinha (84, 12), Frangieh (630, 102), Replogle essential (1,605, 1,197) and Replogle genome-wide (8,916, 4,095) (rows). Each perturbation is scored separately in each cell type or, for Frangieh, each condition. Positives are perturbations detected by pertscan ($q < 0.05$; Santinha: the 12 arrayed-validated effects), as in Fig. 4a. gpAE–NB, gpAE–CRPS, NB–VAE, CRPS, the MSE autoencoder (MSE-AE), scVI–NB, scVI–ZINB and contrastiveVI: mean over five training seeds (**a**) or of the true-positive rate (**b**); the spread across seeds is not drawn. PCA and the zero-shot foundation models UCE, TranscriptFormer and STATE: one fit or inference each.

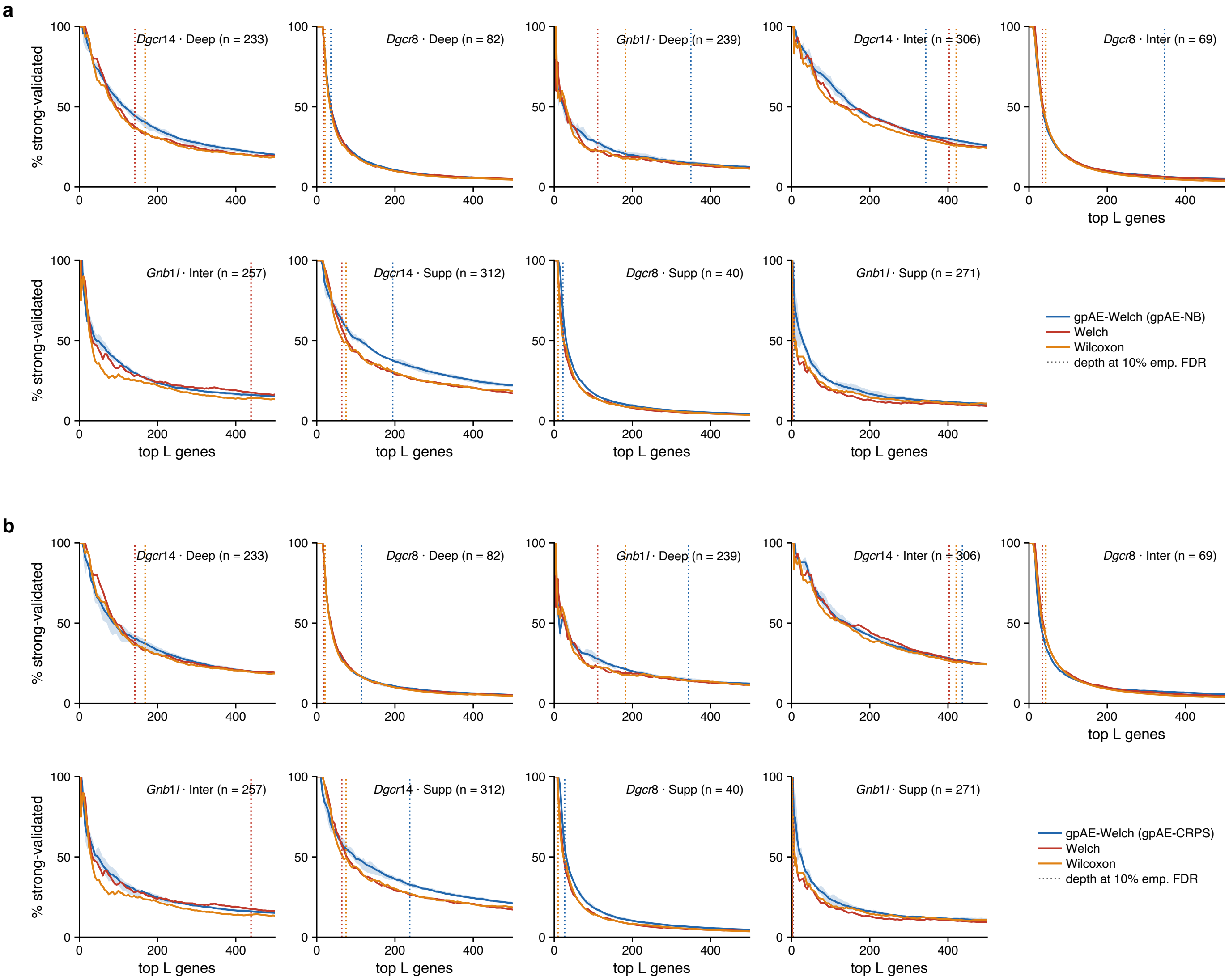

**Supplementary Fig. 5. Precision of the gene rankings against arrayed reference genes at equal list depth.** For each Santinha combination of an arrayed-validated perturbation (*Dgcr14*, *Dgcr8*, *Gnb1l*) and cell type (Deep, deep-layer neurons; Inter, interneurons; Supp, superficial-layer neurons): percentage of the top $L$ genes ($L \leq 500$), ranked by each test's $p$-values, that belong to the strong arrayed reference set (pseudobulk edgeR FDR $< 0.05$, $|\log_2 \mathrm{FC}| > 0.5$; $n$, its size). *Ufd1l* has no arrayed data. **a**,**b**, gpAE–Welch (blue) with the pseudo-posteriors of gpAE–NB (**a**) or gpAE–CRPS (**b**); line, mean over five training seeds; band, range. Unweighted Welch (red) and Wilcoxon rank-sum (orange) tests do not depend on the seed and are the same in **a** and **b**. Dotted vertical lines, each test's list depth at a matched 10% empirical FDR for that combination, with false calls estimated from the gene-level $p$-values of the 72 perturbation tests with no reported effect (gpAE–Welch: mean depth over the five seeds). Summed over the nine combinations, the tests recover 484 (gpAE–Welch, **a**; seed range 469–499), 510 (**b**; 503–517), 350 (Welch) and 351 (Wilcoxon) reference genes at these cutoffs (Fig. 5b). Depths beyond 500 genes lie outside the axes: in **a**, gpAE–Welch for *Dgcr14*–Deep (516) and *Gnb1l*–Inter (592) and Wilcoxon for *Gnb1l*–Inter (536); in **b**, gpAE–Welch for *Dgcr14*–Deep (729), *Dgcr8*–Inter (606) and *Gnb1l*–Inter (711) and Wilcoxon for *Gnb1l*–Inter (536).

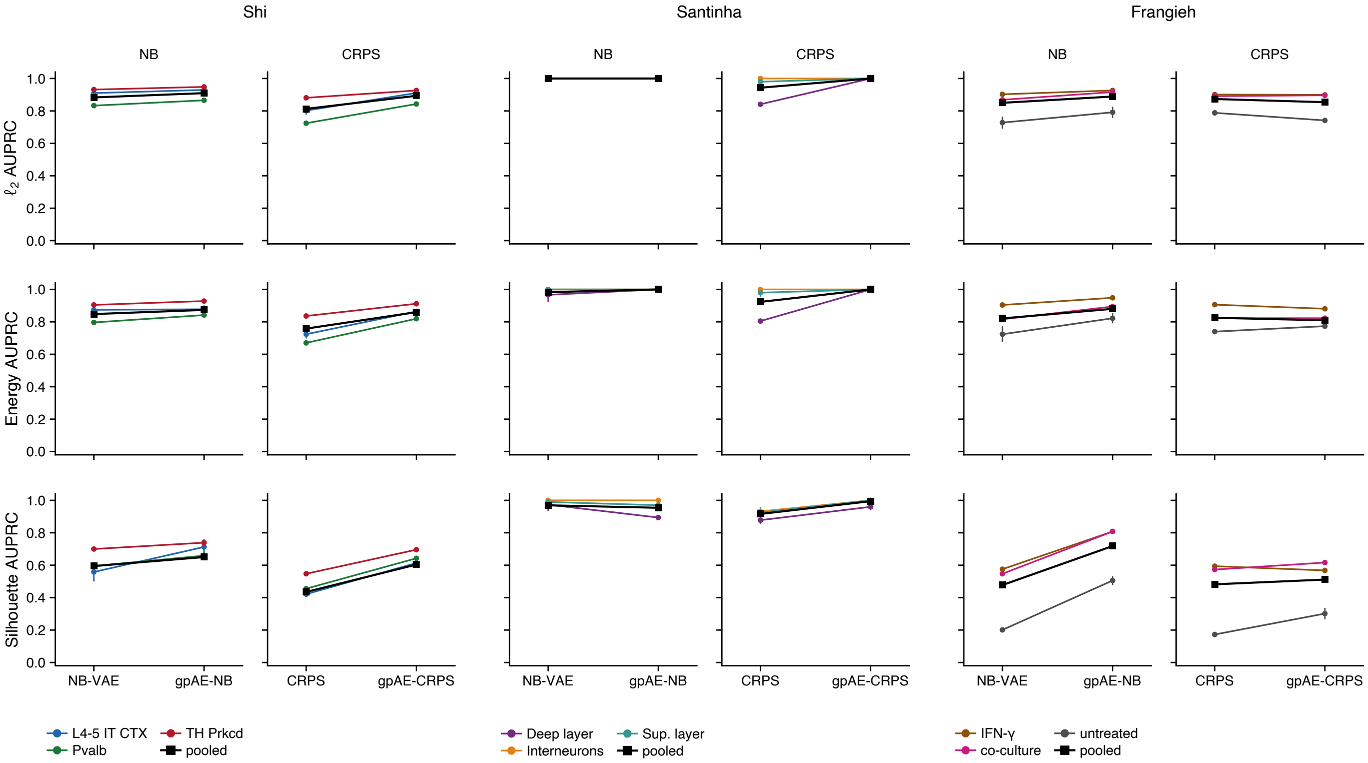

**Supplementary Fig. 6. AUPRC per cell type or condition.** AUPRC of the permutation-calibrated $\ell_2$ distance (top row), energy distance (middle) and silhouette (bottom) on Shi, Santinha and Frangieh, for each unweighted model and the gpAE variant with the same decoder and number of training steps: NB–VAE and gpAE–NB (NB columns), CRPS and gpAE–CRPS (CRPS columns). Colored lines, AUPRC within each cell type (Frangieh: each condition); black squares, tests pooled across cell types or conditions. Mean ± s.d. over five training seeds.

### Supplementary Tables

**Supplementary Table 1. E-test and pertscan, one component at a time, on Santinha.** For each PCA basis (100 PCs) and test statistic, the range over the four combinations of permutation null (arm versus control, the E-test's; cell-type shuffle, pertscan's) and calibration (permutation $p$ with Benjamini–Hochberg correction, the E-test's; $z$ with SAM-style FDR, pertscan's): calls with and without arrayed validation at $q < 0.05$; average precision (AP) for ranking the 12 validated effects (four targets across three cell types) above the 72 other tests; and the share of true-negative pseudo-perturbations (groups of control cells tested against the remaining controls) with $p < 0.05$. All-gene PCA: all 6,968 genes; HVG PCA: the 2,000 highly variable genes, as in the published scPerturb workflow.

| PCA basis | statistic | validated called (of 12) | non-validated called (of 72) | AP | true negatives with $p < 0.05$ |
|---|---|---|---|---|---|
| all-gene PCA | $\ell_2$ | 7 | 0–1 | 0.915–0.924 | 0.046–0.049 |
| | E-distance | 7 | 0–1 | 0.915–0.929 | 0.045–0.049 |
| | energy | 7 | 0–1 | 0.919–0.943 | 0.048–0.051 |
| HVG PCA | $\ell_2$ | 3–4 | 0 | 0.654–0.676 | 0.049–0.051 |
| | E-distance | 3–4 | 0 | 0.655–0.688 | 0.049–0.051 |
| | energy | 3–4 | 0 | 0.693–0.707 | 0.051–0.053 |

**Supplementary Table 2. Perturbation tiers in every dataset.** **(a)** The 12 arrayed-validated effects in Santinha (four targets across three cell types), with their Wilcoxon DEG count and tier. **(b)** Number of perturbation tests in each tier and dataset. The same tier rule applies to every dataset (strong $\geq 50$, mid 6–49, weak $\leq 5$ Wilcoxon DEGs).

**(a)** Santinha positives: the 12 arrayed-validated effects, by tier

| cell type | perturbation | Wilcoxon DEGs | tier |
| --- | --- | --- | --- |
| Interneurons | *Ufd1l* | 2,496 | strong |
| Interneurons | *Gnb1l* | 201 | strong |
| Interneurons | *Dgcr14* | 188 | strong |
| Deep layer | *Dgcr14* | 89 | strong |
| Deep layer | *Gnb1l* | 41 | mid |
| Superficial layer | *Dgcr14* | 31 | mid |
| Interneurons | *Dgcr8* | 25 | mid |
| Deep layer | *Dgcr8* | 17 | mid |
| Superficial layer | *Dgcr8* | 7 | mid |
| Superficial layer | *Gnb1l* | 1 | weak |
| Deep layer | *Ufd1l* | 0 | weak |
| Superficial layer | *Ufd1l* | 0 | weak |

**(b)** Number of tests per tier, every dataset

| dataset | positives are | tests | positives | strong | mid | weak | negatives |
| --- | --- | --- | --- | --- | --- | --- | --- |
| Shi | pertscan ED | 5,293 | 372 | 101 | 119 | 152 | 4,921 |
| Santinha | arrayed-validated | 84 | 12 | 4 | 5 | 3 | 72 |
| Frangieh | pertscan ED | 630 | 102 | 14 | 19 | 69 | 528 |
| Replogle essential | pertscan ED | 1,605 | 1,197 | 736 | 298 | 163 | 408 |
| Replogle genome-wide | pertscan ED | 8,916 | 4,095 | 1,125 | 1,139 | 1,831 | 4,821 |

**Supplementary Table 3. pertscan and the E-test in eight further published screens.** Calls at nominal $q < 0.05$: pertscan with its full null; the E-test on 50 principal components of all genes with the target kept and BH correction within each testing family (cell type, condition, donor, GEM group or library). Recall, perturbations positive in the independent screen that each test calls; rank-biserial, separation of the endpoint between called and uncalled perturbations (1, complete).

| screen | perturbations (families) | controls per family | calls, pertscan / E-test (pertscan-only / both / E-test-only) | independent endpoint: pertscan vs E-test |
|---|---|---|---|---|
| Datlinger[5]<br>knockout, Jurkat | 52 (2) | 614–705 | 2 / 1 (1 / 1 / 0) | CD25 flow: not scorable (2 and 1 calls) |
| Jost[6]<br>titrated CRISPRi, K562 | 125 (1) | 1,000 | 114 / 118 (1 / 113 / 5) | growth: rank-biserial 0.89 vs 0.995 |
| Norman[7]<br>CRISPRa, K562 | 573 (8) | 821–1,000 | 553 / 551 (9 / 544 / 7) | fitness: rank-biserial 0.41 vs 0.29 |
| Papalexi[8]<br>knockout, THP-1 | 70 (3) | 666–965 | 38 / 34 (4 / 34 / 0) | PD-L1 protein (same cells): 23 vs 22 of 26 |
| Schmidt[9]<br>CRISPRa, primary T cells | 716 (16) | 188–266 | 486 / 454 (47 / 439 / 15) | IFN-$\gamma$ screen: 242 vs 227 of 307<br>IL-2 screen: 177 vs 160 of 252 |
| Shifrut[10]<br>knockout, primary CD8 T cells | 80 (4) | 698–1,000 | 44 / 44 (7 / 37 / 7) | proliferation: 8 vs 6 of 12 (donor 1),<br>9 vs 9 of 12 (donor 2) |
| Tian[11]<br>CRISPRi, iPSC-derived neurons | 253 (4) | 70–104 | 7 / 8 (0 / 7 / 1) | survival, flow: $\leq$3 positives called by either |
| Tian[11]<br>CRISPRa, iPSC-derived neurons | 170 (2) | 147–158 | 50 / 45 (9 / 41 / 4) | survival: 16 vs 13 of 33 |

**Supplementary Table 4. Latent-space separation, all perturbations pooled, every method.** Fig. 4a with every method and dataset, including scVI–ZINB, contrastiveVI+ and Santinha: AUPRC of the permutation-calibrated $\ell_2$ distance, energy distance and silhouette, all positives pooled over cell types or conditions. Trained methods: mean ± s.d. over five training seeds; PCA: one fit; UCE, TranscriptFormer and STATE: one inference of the pretrained model. Bold: highest value in the column.

| | Shi | | | Santinha | | | Frangieh | | | Replogle essential | | | Replogle genome-wide | | |
|---|---|---|---|---|---|---|---|---|---|---|---|---|---|---|---|
| positives | 372 | | | 12 | | | 102 | | | 1,197 | | | 4,095 | | |
| negatives | 4,921 | | | 72 | | | 528 | | | 408 | | | 4,821 | | |
| chance | 0.070 | | | 0.143 | | | 0.162 | | | 0.746 | | | 0.459 | | |
| AUPRC | $\ell_2$ | energy | silhouette | $\ell_2$ | energy | silhouette | $\ell_2$ | energy | silhouette | $\ell_2$ | energy | silhouette | $\ell_2$ | energy | silhouette |
| gpAE–NB | **0.91 ± 0.00** | **0.87 ± 0.01** | **0.65 ± 0.01** | **1.00 ± 0.00** | **1.00 ± 0.00** | 0.95 ± 0.01 | **0.89 ± 0.01** | **0.88 ± 0.01** | **0.72**† **± 0.01** | 0.992 ± 0.000 | 0.991 ± 0.000 | 0.956 ± 0.004 | 0.94 ± 0.01 | 0.940 ± 0.001 | 0.77 ± 0.01 |
| gpAE–CRPS | 0.89 ± 0.00 | 0.86 ± 0.01 | 0.60 ± 0.00 | **1.00 ± 0.00** | **1.00 ± 0.00** | **0.99 ± 0.00** | 0.85 ± 0.01 | 0.81 ± 0.01 | 0.51 ± 0.01 | **0.993 ± 0.000** | **0.992 ± 0.000** | **0.961 ± 0.000** | **0.95 ± 0.00** | **0.942 ± 0.001** | **0.84 ± 0.00** |
| NB–VAE | 0.88 ± 0.00 | 0.85 ± 0.00 | 0.59 ± 0.01 | **1.00 ± 0.00** | 0.98 ± 0.02 | 0.97 ± 0.01 | 0.85 ± 0.01 | 0.82 ± 0.01 | 0.48 ± 0.01 | 0.990 ± 0.000 | 0.990 ± 0.000 | 0.949 ± 0.003 | 0.93 ± 0.00 | 0.930 ± 0.000 | 0.78 ± 0.01 |
| CRPS | 0.81 ± 0.01 | 0.76 ± 0.01 | 0.43 ± 0.01 | 0.94 ± 0.01 | 0.92 ± 0.01 | 0.92 ± 0.01 | 0.87 ± 0.01 | 0.83 ± 0.00 | 0.48 ± 0.00 | 0.989 ± 0.000 | 0.988 ± 0.000 | 0.955 ± 0.000 | 0.93 ± 0.00 | 0.911 ± 0.002 | 0.81 ± 0.00 |
| MSE-AE | 0.80 ± 0.01 | 0.76 ± 0.01 | 0.43 ± 0.01 | 0.96 ± 0.02 | 0.93 ± 0.02 | 0.87 ± 0.03 | 0.85 ± 0.01 | 0.84 ± 0.01 | 0.41 ± 0.01 | 0.989 ± 0.000 | 0.989 ± 0.000 | 0.953 ± 0.002 | 0.93 ± 0.00 | 0.918 ± 0.003 | 0.81 ± 0.00 |
| scVI–NB | 0.88 ± 0.00 | 0.84 ± 0.00 | 0.56 ± 0.01 | **1.00 ± 0.00** | **1.00 ± 0.00** | 0.98 ± 0.01 | 0.88 ± 0.00 | 0.84 ± 0.01 | 0.48 ± 0.01 | 0.989 ± 0.000 | 0.989 ± 0.000 | 0.954 ± 0.002 | 0.93 ± 0.00 | 0.928 ± 0.003 | 0.78 ± 0.01 |
| scVI–ZINB | 0.88 ± 0.00 | 0.84 ± 0.00 | 0.57 ± 0.01 | **1.00 ± 0.00** | **1.00 ± 0.00** | 0.97 ± 0.01 | 0.88 ± 0.01 | 0.84 ± 0.01 | 0.48 ± 0.01 | 0.989 ± 0.000 | 0.988 ± 0.000 | 0.950 ± 0.002 | 0.93 ± 0.00 | 0.928 ± 0.001 | 0.78 ± 0.00 |
| contrastiveVI | 0.75 ± 0.03 | 0.63 ± 0.09 | 0.47 ± 0.00 | 0.90 ± 0.01 | 0.87 ± 0.01 | 0.90 ± 0.02 | 0.83 ± 0.01 | 0.73 ± 0.02 | 0.45 ± 0.01 | 0.978 ± 0.007 | 0.960 ± 0.007 | 0.954 ± 0.001 | 0.75 ± 0.06 | 0.654 ± 0.056 | 0.78 ± 0.03 |
| contrastiveVI+ | 0.49 ± 0.04 | 0.46 ± 0.07 | 0.47 ± 0.02 | 0.65 ± 0.19 | 0.52 ± 0.15 | 0.65 ± 0.19 | 0.51 ± 0.02 | 0.53 ± 0.03 | 0.44 ± 0.06 | 0.946 ± 0.012 | 0.921 ± 0.042 | 0.935 ± 0.018 | 0.83 ± 0.01 | 0.802 ± 0.018 | 0.81 ± 0.02 |
| PCA | 0.70 | 0.66 | 0.37 | 0.79 | 0.80 | 0.56 | 0.87 | 0.80 | 0.42 | 0.986 | 0.987 | 0.954 | 0.94 | 0.921 | 0.80 |
| UCE | 0.35 | 0.34 | 0.24 | 0.43 | 0.41 | 0.47 | 0.60 | 0.51 | 0.39 | 0.968 | 0.962 | 0.932 | 0.86 | 0.836 | 0.75 |
| TranscriptFormer | 0.46 | 0.46 | 0.31 | 0.55 | 0.53 | 0.46 | 0.65 | 0.53 | 0.39 | 0.972 | 0.975 | 0.940 | 0.84 | 0.831 | 0.76 |
| STATE | 0.76 | 0.73 | 0.36 | 0.92 | 0.87 | 0.77 | 0.83 | 0.73 | 0.38 | 0.991 | 0.990 | 0.947 | 0.93 | 0.904 | 0.77 |

† Frangieh, gpAE–NB, silhouette: partly in-sample. In the half-data check (Supplementary Table 7) its pooled AUPRC is 0.598 on the cells it trained on and 0.408 on held-out cells; NB–VAE: 0.468 and 0.433. On held-out cells, gpAE–NB does not exceed NB–VAE on this statistic.

**Supplementary Table 5. Latent-space separation by perturbation tier, every method.** AUPRC of the permutation-calibrated **(a)** $\ell_2$ distance, **(b)** energy distance and **(c)** silhouette, pooling tests across cell types or conditions, for all positives and for the strong, mid and weak tiers (Fig. 4; tiers in Supplementary Table 2). Trained methods: mean ± s.d. over five training seeds; PCA: one fit; UCE, TranscriptFormer and STATE: one inference of the pretrained model. Bold: highest value in the column. Positives, negatives and chance (positives / tests) are listed once, in (a).

**(a)** $\ell_2$ distance

| | Shi | | | | Santinha | | | | Frangieh | | | | Replogle essential | | | | Replogle genome-wide | | | |
|---|---|---|---|---|---|---|---|---|---|---|---|---|---|---|---|---|---|---|---|---|
| AUPRC | all | strong | mid | weak | all | strong | mid | weak | all | strong | mid | weak | all | strong | mid | weak | all | strong | mid | weak |
| positives | 372 | 101 | 119 | 152 | 12 | 4 | 5 | 3 | 102 | 14 | 19 | 69 | 1,197 | 736 | 298 | 163 | 4,095 | 1,125 | 1,139 | 1,831 |
| negatives | 4,921 | | | | 72 | | | | 528 | | | | 408 | | | | 4,821 | | | |
| chance | 0.070 | 0.020 | 0.024 | 0.030 | 0.143 | 0.053 | 0.065 | 0.040 | 0.162 | 0.026 | 0.035 | 0.116 | 0.746 | 0.643 | 0.422 | 0.285 | 0.459 | 0.189 | 0.191 | 0.275 |
| gpAE–NB | **0.91 ± 0.00** | 0.991 ± 0.003 | **0.87 ± 0.01** | **0.699 ± 0.010** | **1.00 ± 0.00** | **1.00 ± 0.00** | **1.00 ± 0.00** | **1.00 ± 0.00** | **0.89 ± 0.01** | **1.000 ± 0.000** | 0.966 ± 0.017 | **0.78 ± 0.02** | 0.992 ± 0.000 | **1.000 ± 0.000** | 0.977 ± 0.001 | 0.74 ± 0.00 | 0.94 ± 0.01 | **1.00 ± 0.00** | 0.94 ± 0.02 | 0.72 ± 0.03 |
| gpAE–CRPS | 0.89 ± 0.00 | **0.992 ± 0.001** | 0.86 ± 0.01 | 0.646 ± 0.007 | **1.00 ± 0.00** | **1.00 ± 0.00** | **1.00 ± 0.00** | **1.00 ± 0.00** | 0.85 ± 0.01 | **1.000 ± 0.000** | **0.971 ± 0.016** | 0.71 ± 0.01 | **0.993 ± 0.000** | **1.000 ± 0.000** | **0.979 ± 0.001** | **0.76 ± 0.01** | **0.95 ± 0.00** | **1.00 ± 0.00** | **0.97 ± 0.00** | **0.82 ± 0.00** |
| NB–VAE | 0.88 ± 0.00 | 0.980 ± 0.001 | 0.81 ± 0.00 | 0.679 ± 0.012 | **1.00 ± 0.00** | **1.00 ± 0.00** | **1.00 ± 0.00** | **1.00 ± 0.00** | 0.85 ± 0.01 | **1.000 ± 0.000** | 0.964 ± 0.009 | 0.69 ± 0.02 | 0.990 ± 0.000 | **1.000 ± 0.000** | 0.970 ± 0.001 | 0.71 ± 0.01 | 0.93 ± 0.00 | **1.00 ± 0.00** | 0.95 ± 0.01 | 0.73 ± 0.01 |
| CRPS | 0.81 ± 0.01 | 0.931 ± 0.009 | 0.69 ± 0.03 | 0.568 ± 0.006 | 0.94 ± 0.01 | **1.00 ± 0.00** | 0.81 ± 0.03 | **1.00 ± 0.00** | 0.87 ± 0.01 | **1.000 ± 0.000** | 0.941 ± 0.007 | 0.75 ± 0.01 | 0.989 ± 0.000 | **1.000 ± 0.000** | 0.961 ± 0.001 | 0.69 ± 0.01 | 0.93 ± 0.00 | **1.00 ± 0.00** | 0.93 ± 0.00 | 0.72 ± 0.01 |
| MSE-AE | 0.80 ± 0.01 | 0.937 ± 0.007 | 0.63 ± 0.03 | 0.580 ± 0.016 | 0.96 ± 0.02 | **1.00 ± 0.00** | 0.86 ± 0.08 | 0.96 ± 0.09 | 0.85 ± 0.01 | **1.000 ± 0.000** | 0.913 ± 0.012 | 0.70 ± 0.01 | 0.989 ± 0.000 | **1.000 ± 0.000** | 0.962 ± 0.003 | 0.70 ± 0.01 | 0.93 ± 0.00 | **1.00 ± 0.00** | 0.95 ± 0.00 | 0.75 ± 0.01 |
| scVI–NB | 0.88 ± 0.00 | 0.977 ± 0.001 | 0.79 ± 0.01 | 0.696 ± 0.008 | **1.00 ± 0.00** | **1.00 ± 0.00** | **1.00 ± 0.00** | **1.00 ± 0.00** | 0.88 ± 0.00 | **1.000 ± 0.000** | 0.969 ± 0.005 | 0.74 ± 0.01 | 0.989 ± 0.000 | **1.000 ± 0.000** | 0.964 ± 0.001 | 0.70 ± 0.00 | 0.93 ± 0.00 | **1.00 ± 0.00** | 0.95 ± 0.01 | 0.73 ± 0.01 |
| scVI–ZINB | 0.88 ± 0.00 | 0.979 ± 0.001 | 0.79 ± 0.01 | 0.692 ± 0.006 | **1.00 ± 0.00** | **1.00 ± 0.00** | **1.00 ± 0.00** | **1.00 ± 0.00** | 0.88 ± 0.01 | **1.000 ± 0.000** | **0.971 ± 0.009** | 0.74 ± 0.01 | 0.989 ± 0.000 | **1.000 ± 0.000** | 0.962 ± 0.001 | 0.69 ± 0.01 | 0.93 ± 0.00 | **1.00 ± 0.00** | 0.94 ± 0.00 | 0.72 ± 0.01 |
| contrastiveVI | 0.75 ± 0.03 | 0.914 ± 0.024 | 0.55 ± 0.05 | 0.501 ± 0.053 | 0.90 ± 0.01 | **1.00 ± 0.00** | 0.69 ± 0.03 | **1.00 ± 0.00** | 0.83 ± 0.01 | **1.000 ± 0.000** | 0.949 ± 0.027 | 0.67 ± 0.02 | 0.978 ± 0.007 | 0.998 ± 0.002 | 0.898 ± 0.043 | 0.55 ± 0.08 | 0.75 ± 0.06 | 0.92 ± 0.06 | 0.51 ± 0.15 | 0.37 ± 0.07 |
| contrastiveVI+ | 0.49 ± 0.04 | 0.715 ± 0.054 | 0.28 ± 0.04 | 0.239 ± 0.030 | 0.65 ± 0.19 | 0.85 ± 0.24 | 0.51 ± 0.24 | 0.24 ± 0.24 | 0.51 ± 0.02 | 0.880 ± 0.085 | 0.314 ± 0.074 | 0.29 ± 0.03 | 0.946 ± 0.012 | 0.981 ± 0.008 | 0.657 ± 0.077 | 0.40 ± 0.07 | 0.83 ± 0.01 | 0.97 ± 0.01 | 0.71 ± 0.03 | 0.52 ± 0.02 |
| PCA | 0.70 | 0.853 | 0.34 | 0.505 | 0.79 | 0.88 | 0.53 | 0.56 | 0.87 | **1.000** | 0.865 | 0.77 | 0.986 | 0.999 | 0.939 | 0.68 | 0.94 | **1.00** | 0.93 | 0.77 |
| UCE | 0.35 | 0.491 | 0.10 | 0.110 | 0.43 | 0.58 | 0.21 | 0.07 | 0.60 | **1.000** | 0.542 | 0.31 | 0.968 | 0.993 | 0.794 | 0.49 | 0.86 | 0.98 | 0.75 | 0.56 |
| TranscriptFormer | 0.46 | 0.674 | 0.15 | 0.201 | 0.55 | 0.77 | 0.34 | 0.12 | 0.65 | 0.995 | 0.654 | 0.40 | 0.972 | 0.994 | 0.821 | 0.50 | 0.84 | 0.97 | 0.67 | 0.50 |
| STATE | 0.76 | 0.983 | 0.55 | 0.350 | 0.92 | **1.00** | 0.78 | 0.64 | 0.83 | **1.000** | 0.943 | 0.67 | 0.991 | **1.000** | 0.973 | 0.72 | 0.93 | **1.00** | 0.94 | 0.72 |

#### Supplementary Table 5. Latent-space separation by perturbation tier, every method (continued).

**(b)** energy distance

| | Shi | | | | Santinha | | | | Frangieh | | | | Replogle essential | | | | Replogle genome-wide | | | |
|---|---|---|---|---|---|---|---|---|---|---|---|---|---|---|---|---|---|---|---|---|
| AUPRC | all | strong | mid | weak | all | strong | mid | weak | all | strong | mid | weak | all | strong | mid | weak | all | strong | mid | weak |
| gpAE–NB | **0.87 ± 0.01** | **0.99 ± 0.00** | **0.852 ± 0.010** | **0.60 ± 0.02** | **1.00 ± 0.00** | **1.00 ± 0.00** | **1.00 ± 0.00** | **1.00 ± 0.00** | **0.88 ± 0.01** | **1.00 ± 0.00** | 0.944 ± 0.018 | **0.77 ± 0.01** | 0.991 ± 0.000 | **1.000 ± 0.000** | 0.97 ± 0.00 | 0.72 ± 0.01 | 0.940 ± 0.001 | **1.000 ± 0.000** | **0.961 ± 0.002** | 0.76 ± 0.00 |
| gpAE–CRPS | 0.86 ± 0.01 | 0.98 ± 0.00 | 0.846 ± 0.010 | 0.57 ± 0.01 | **1.00 ± 0.00** | **1.00 ± 0.00** | **1.00 ± 0.00** | **1.00 ± 0.00** | 0.81 ± 0.01 | **1.00 ± 0.00** | 0.944 ± 0.012 | 0.64 ± 0.01 | **0.992 ± 0.000** | **1.000 ± 0.000** | **0.98 ± 0.00** | **0.75 ± 0.00** | **0.942 ± 0.001** | **1.000 ± 0.000** | 0.960 ± 0.001 | **0.78 ± 0.01** |
| NB–VAE | 0.85 ± 0.00 | 0.98 ± 0.00 | 0.800 ± 0.007 | 0.58 ± 0.02 | 0.98 ± 0.02 | **1.00 ± 0.00** | 0.93 ± 0.07 | **1.00 ± 0.00** | 0.82 ± 0.01 | **1.00 ± 0.00** | 0.946 ± 0.013 | 0.65 ± 0.03 | 0.990 ± 0.000 | **1.000 ± 0.000** | 0.97 ± 0.00 | 0.70 ± 0.00 | 0.930 ± 0.000 | **1.000 ± 0.000** | 0.947 ± 0.001 | 0.73 ± 0.00 |
| CRPS | 0.76 ± 0.01 | 0.92 ± 0.01 | 0.656 ± 0.021 | 0.45 ± 0.01 | 0.92 ± 0.01 | **1.00 ± 0.00** | 0.76 ± 0.03 | **1.00 ± 0.00** | 0.83 ± 0.00 | **1.00 ± 0.00** | 0.902 ± 0.005 | 0.68 ± 0.01 | 0.988 ± 0.000 | **1.000 ± 0.000** | 0.96 ± 0.00 | 0.67 ± 0.01 | 0.911 ± 0.002 | 0.999 ± 0.000 | 0.913 ± 0.006 | 0.67 ± 0.01 |
| MSE-AE | 0.76 ± 0.01 | 0.93 ± 0.01 | 0.622 ± 0.036 | 0.48 ± 0.02 | 0.93 ± 0.02 | **1.00 ± 0.00** | 0.79 ± 0.06 | **1.00 ± 0.00** | 0.84 ± 0.01 | **1.00 ± 0.00** | 0.919 ± 0.019 | 0.70 ± 0.02 | 0.989 ± 0.000 | **1.000 ± 0.000** | 0.96 ± 0.00 | 0.68 ± 0.01 | 0.918 ± 0.003 | **1.000 ± 0.000** | 0.927 ± 0.006 | 0.70 ± 0.01 |
| scVI–NB | 0.84 ± 0.00 | 0.97 ± 0.00 | 0.773 ± 0.009 | 0.56 ± 0.01 | **1.00 ± 0.00** | **1.00 ± 0.00** | **1.00 ± 0.00** | **1.00 ± 0.00** | 0.84 ± 0.01 | **1.00 ± 0.00** | 0.943 ± 0.007 | 0.69 ± 0.01 | 0.989 ± 0.000 | **1.000 ± 0.000** | 0.96 ± 0.00 | 0.69 ± 0.00 | 0.928 ± 0.003 | **1.000 ± 0.000** | 0.943 ± 0.005 | 0.72 ± 0.01 |
| scVI–ZINB | 0.84 ± 0.00 | 0.97 ± 0.00 | 0.774 ± 0.009 | 0.58 ± 0.01 | **1.00 ± 0.00** | **1.00 ± 0.00** | **1.00 ± 0.00** | **1.00 ± 0.00** | 0.84 ± 0.01 | **1.00 ± 0.00** | **0.948 ± 0.008** | 0.69 ± 0.01 | 0.988 ± 0.000 | **1.000 ± 0.000** | 0.96 ± 0.00 | 0.68 ± 0.01 | 0.928 ± 0.001 | **1.000 ± 0.000** | 0.942 ± 0.001 | 0.72 ± 0.00 |
| contrastiveVI | 0.63 ± 0.09 | 0.87 ± 0.05 | 0.443 ± 0.116 | 0.30 ± 0.09 | 0.87 ± 0.01 | **1.00 ± 0.00** | 0.64 ± 0.01 | **1.00 ± 0.00** | 0.73 ± 0.02 | **1.00 ± 0.00** | 0.914 ± 0.033 | 0.50 ± 0.05 | 0.960 ± 0.007 | 0.990 ± 0.005 | 0.77 ± 0.04 | 0.37 ± 0.02 | 0.654 ± 0.056 | 0.815 ± 0.092 | 0.301 ± 0.073 | 0.27 ± 0.02 |
| contrastiveVI+ | 0.46 ± 0.07 | 0.67 ± 0.05 | 0.241 ± 0.081 | 0.19 ± 0.07 | 0.52 ± 0.15 | 0.79 ± 0.22 | 0.38 ± 0.18 | 0.05 ± 0.02 | 0.53 ± 0.03 | 0.87 ± 0.06 | 0.331 ± 0.101 | 0.32 ± 0.04 | 0.921 ± 0.042 | 0.952 ± 0.044 | 0.57 ± 0.17 | 0.36 ± 0.10 | 0.802 ± 0.018 | 0.951 ± 0.018 | 0.651 ± 0.032 | 0.44 ± 0.02 |
| PCA | 0.66 | 0.86 | 0.338 | 0.36 | 0.80 | 0.89 | 0.56 | 0.66 | 0.80 | **1.00** | 0.863 | 0.63 | 0.987 | **1.000** | 0.94 | 0.68 | 0.921 | **1.000** | 0.911 | 0.72 |
| UCE | 0.34 | 0.46 | 0.107 | 0.10 | 0.41 | 0.59 | 0.21 | 0.06 | 0.51 | **1.00** | 0.379 | 0.27 | 0.962 | 0.990 | 0.75 | 0.45 | 0.836 | 0.964 | 0.703 | 0.51 |
| TranscriptFormer | 0.46 | 0.70 | 0.149 | 0.16 | 0.53 | 0.73 | 0.34 | 0.10 | 0.53 | 0.96 | 0.426 | 0.26 | 0.975 | 0.996 | 0.86 | 0.54 | 0.831 | 0.970 | 0.663 | 0.48 |
| STATE | 0.73 | 0.98 | 0.535 | 0.31 | 0.87 | **1.00** | 0.70 | 0.57 | 0.73 | **1.00** | 0.868 | 0.49 | 0.990 | **1.000** | 0.97 | 0.71 | 0.904 | 0.999 | 0.890 | 0.61 |

#### Supplementary Table 5. Latent-space separation by perturbation tier, every method (continued).

**(c)** silhouette

| | Shi | | | | Santinha | | | | Frangieh | | | | Replogle essential | | | | Replogle genome-wide | | | |
|---|---|---|---|---|---|---|---|---|---|---|---|---|---|---|---|---|---|---|---|---|
| AUPRC | all | strong | mid | weak | all | strong | mid | weak | all | strong | mid | weak | all | strong | mid | weak | all | strong | mid | weak |
| gpAE–NB | **0.65 ± 0.01** | **0.91 ± 0.01** | **0.44 ± 0.01** | **0.34 ± 0.01** | 0.95 ± 0.01 | **1.00 ± 0.00** | **1.00 ± 0.00** | 0.45 ± 0.05 | **0.72† ± 0.01** | **0.94† ± 0.01** | **0.55† ± 0.02** | **0.56† ± 0.02** | 0.956 ± 0.004 | 0.986 ± 0.003 | 0.68 ± 0.03 | 0.46 ± 0.01 | 0.77 ± 0.01 | 0.90 ± 0.02 | 0.47 ± 0.04 | 0.43 ± 0.01 |
| gpAE–CRPS | 0.60 ± 0.00 | 0.83 ± 0.00 | 0.40 ± 0.01 | 0.30 ± 0.01 | **0.99 ± 0.00** | **1.00 ± 0.00** | **1.00 ± 0.00** | **0.93 ± 0.04** | 0.51 ± 0.01 | 0.76 ± 0.01 | 0.23 ± 0.02 | 0.37 ± 0.01 | **0.961 ± 0.000** | **0.990 ± 0.000** | **0.72 ± 0.00** | 0.48 ± 0.00 | **0.84 ± 0.00** | **0.97 ± 0.00** | **0.67 ± 0.00** | **0.53 ± 0.00** |
| NB–VAE | 0.59 ± 0.01 | 0.84 ± 0.01 | 0.34 ± 0.02 | 0.32 ± 0.01 | 0.97 ± 0.01 | **1.00 ± 0.00** | **1.00 ± 0.00** | 0.65 ± 0.12 | 0.48 ± 0.01 | 0.92 ± 0.02 | 0.24 ± 0.03 | 0.27 ± 0.01 | 0.949 ± 0.003 | 0.979 ± 0.003 | 0.64 ± 0.02 | 0.45 ± 0.01 | 0.78 ± 0.01 | 0.91 ± 0.01 | 0.49 ± 0.02 | 0.44 ± 0.01 |
| CRPS | 0.43 ± 0.01 | 0.59 ± 0.02 | 0.16 ± 0.01 | 0.24 ± 0.00 | 0.92 ± 0.01 | **1.00 ± 0.00** | 0.73 ± 0.04 | 0.87 ± 0.00 | 0.48 ± 0.00 | 0.90 ± 0.00 | 0.26 ± 0.01 | 0.29 ± 0.01 | 0.955 ± 0.000 | 0.986 ± 0.000 | 0.67 ± 0.00 | 0.46 ± 0.00 | 0.81 ± 0.00 | 0.95 ± 0.00 | 0.60 ± 0.01 | 0.49 ± 0.00 |
| MSE-AE | 0.43 ± 0.01 | 0.58 ± 0.01 | 0.16 ± 0.01 | 0.25 ± 0.01 | 0.87 ± 0.03 | 0.94 ± 0.08 | 0.91 ± 0.06 | 0.24 ± 0.09 | 0.41 ± 0.01 | 0.78 ± 0.01 | 0.16 ± 0.02 | 0.23 ± 0.01 | 0.953 ± 0.002 | 0.983 ± 0.001 | 0.67 ± 0.01 | 0.46 ± 0.00 | 0.81 ± 0.00 | 0.95 ± 0.00 | 0.61 ± 0.01 | 0.50 ± 0.00 |
| scVI–NB | 0.56 ± 0.01 | 0.81 ± 0.01 | 0.27 ± 0.01 | 0.30 ± 0.01 | 0.98 ± 0.01 | **1.00 ± 0.00** | **1.00 ± 0.00** | 0.75 ± 0.06 | 0.48 ± 0.01 | 0.92 ± 0.02 | 0.24 ± 0.02 | 0.28 ± 0.01 | 0.954 ± 0.002 | 0.985 ± 0.002 | 0.67 ± 0.01 | 0.45 ± 0.01 | 0.78 ± 0.01 | 0.92 ± 0.01 | 0.49 ± 0.02 | 0.44 ± 0.01 |
| scVI–ZINB | 0.57 ± 0.01 | 0.82 ± 0.01 | 0.30 ± 0.01 | 0.30 ± 0.01 | 0.97 ± 0.01 | **1.00 ± 0.00** | **1.00 ± 0.00** | 0.61 ± 0.13 | 0.48 ± 0.01 | 0.92 ± 0.01 | 0.24 ± 0.01 | 0.28 ± 0.01 | 0.950 ± 0.002 | 0.982 ± 0.002 | 0.64 ± 0.01 | 0.44 ± 0.00 | 0.78 ± 0.00 | 0.91 ± 0.01 | 0.49 ± 0.01 | 0.44 ± 0.00 |
| contrastiveVI | 0.47 ± 0.00 | 0.65 ± 0.01 | 0.18 ± 0.01 | 0.27 ± 0.00 | 0.90 ± 0.02 | **1.00 ± 0.00** | 0.75 ± 0.05 | 0.63 ± 0.07 | 0.45 ± 0.01 | 0.90 ± 0.01 | 0.24 ± 0.01 | 0.25 ± 0.01 | 0.954 ± 0.001 | 0.987 ± 0.001 | 0.66 ± 0.01 | 0.44 ± 0.00 | 0.78 ± 0.03 | 0.92 ± 0.06 | 0.53 ± 0.09 | 0.46 ± 0.03 |
| contrastiveVI+ | 0.47 ± 0.02 | 0.70 ± 0.04 | 0.24 ± 0.03 | 0.22 ± 0.03 | 0.65 ± 0.19 | 0.85 ± 0.20 | 0.40 ± 0.16 | 0.51 ± 0.42 | 0.44 ± 0.06 | 0.73 ± 0.19 | 0.21 ± 0.05 | 0.25 ± 0.04 | 0.935 ± 0.018 | 0.967 ± 0.020 | 0.57 ± 0.09 | 0.38 ± 0.04 | 0.81 ± 0.02 | 0.95 ± 0.03 | 0.63 ± 0.07 | 0.47 ± 0.02 |
| PCA | 0.37 | 0.49 | 0.11 | 0.21 | 0.56 | 0.54 | 0.46 | 0.44 | 0.42 | 0.81 | 0.18 | 0.25 | 0.954 | 0.986 | 0.67 | 0.45 | 0.80 | 0.94 | 0.58 | 0.50 |
| UCE | 0.24 | 0.30 | 0.09 | 0.08 | 0.47 | 0.52 | 0.19 | 0.40 | 0.39 | 0.78 | 0.14 | 0.22 | 0.932 | 0.954 | 0.62 | 0.40 | 0.75 | 0.83 | 0.47 | 0.44 |
| TranscriptFormer | 0.31 | 0.39 | 0.10 | 0.16 | 0.46 | 0.53 | 0.41 | 0.08 | 0.39 | 0.80 | 0.12 | 0.22 | 0.940 | 0.968 | 0.61 | 0.41 | 0.76 | 0.87 | 0.49 | 0.46 |
| STATE | 0.36 | 0.53 | 0.14 | 0.13 | 0.77 | 0.78 | 0.61 | 0.73 | 0.38 | 0.73 | 0.12 | 0.24 | 0.947 | 0.970 | 0.70 | **0.49** | 0.77 | 0.87 | 0.50 | 0.48 |

† Frangieh, gpAE–NB, silhouette: partly in-sample. In the half-data check (Supplementary Table 7) its pooled AUPRC is 0.598 on the cells it trained on and 0.408 on held-out cells; NB–VAE: 0.468 and 0.433. On held-out cells, gpAE–NB does not exceed NB–VAE on this statistic.

**Supplementary Table 6. Weight ablation: which genes are weighted and what the sampling boosts add.** AUPRC of the permutation-calibrated $\ell_2$ distance (one seed) for gpAE with sampling boosts (reference), without boosts, without boosts and with the gene weights permuted across genes, and with all weights 1 (the unweighted backbone). Shi, Frangieh, Replogle essential and Replogle genome-wide; all positives and the strong, mid and weak tiers.

| dataset · run | all | strong | mid | weak |
|---|---|---|---|---|
| *Shi*, gpAE–NB | | | | |
| with sampling boosts (reference) | 0.915 | 0.989 | 0.888 | 0.707 |
| without boosts | 0.903 | 0.988 | 0.841 | 0.697 |
| without boosts, permuted weights | 0.702 | 0.896 | 0.546 | 0.389 |
| all weights 1 (NB–VAE) | 0.878 | 0.980 | 0.807 | 0.666 |
| *Shi*, gpAE–CRPS | | | | |
| with sampling boosts (reference) | 0.895 | 0.992 | 0.874 | 0.648 |
| without boosts | 0.888 | 0.988 | 0.843 | 0.648 |
| without boosts, permuted weights | 0.745 | 0.928 | 0.641 | 0.400 |
| all weights 1 (CRPS) | 0.817 | 0.935 | 0.711 | 0.567 |
| *Frangieh*, gpAE–NB | | | | |
| with sampling boosts (reference) | 0.895 | 1.000 | 0.971 | 0.789 |
| without boosts | 0.878 | 1.000 | 0.941 | 0.761 |
| without boosts, permuted weights | 0.557 | 1.000 | 0.460 | 0.304 |
| all weights 1 (NB–VAE) | 0.857 | 1.000 | 0.970 | 0.705 |
| *Frangieh*, gpAE–CRPS | | | | |
| with sampling boosts (reference) | 0.860 | 1.000 | 0.985 | 0.716 |
| without boosts | 0.841 | 1.000 | 0.967 | 0.685 |
| without boosts, permuted weights | 0.621 | 0.951 | 0.603 | 0.370 |
| all weights 1 (CRPS) | 0.869 | 1.000 | 0.939 | 0.748 |
| *Replogle essential*, gpAE–NB | | | | |
| with sampling boosts (reference) | 0.991 | 1.000 | 0.974 | 0.726 |
| without boosts | 0.991 | 1.000 | 0.973 | 0.707 |
| without boosts, permuted weights | 0.990 | 1.000 | 0.970 | 0.707 |
| all weights 1 (NB–VAE) | 0.989 | 1.000 | 0.968 | 0.696 |
| *Replogle essential*, gpAE–CRPS | | | | |
| with sampling boosts (reference) | 0.992 | 1.000 | 0.979 | 0.753 |
| without boosts | 0.992 | 1.000 | 0.979 | 0.750 |
| without boosts, permuted weights | 0.989 | 1.000 | 0.960 | 0.715 |
| all weights 1 (CRPS) | 0.988 | 1.000 | 0.961 | 0.681 |
| *Replogle genome-wide*, gpAE–NB | | | | |
| with sampling boosts (reference) | 0.943 | 1.000 | 0.959 | 0.762 |
| without boosts | 0.935 | 1.000 | 0.939 | 0.718 |
| without boosts, permuted weights | 0.920 | 1.000 | 0.931 | 0.679 |
| all weights 1 (NB–VAE) | 0.932 | 1.000 | 0.941 | 0.722 |
| *Replogle genome-wide*, gpAE–CRPS | | | | |
| with sampling boosts (reference) | 0.955 | 1.000 | 0.974 | 0.821 |
| without boosts | 0.953 | 1.000 | 0.973 | 0.814 |
| without boosts, permuted weights | 0.921 | 1.000 | 0.933 | 0.704 |
| all weights 1 (CRPS) | 0.928 | 1.000 | 0.937 | 0.726 |

**Supplementary Table 7. Separation on training versus held-out cells.** gpAE–NB and gpAE–CRPS (on Frangieh also the unweighted NB–VAE and CRPS) were trained on one half of each dataset's cells and scored on both halves (one seed). Each entry is the AUPRC on the training half minus that on the held-out half, pooling perturbation tests across cell types or conditions, with its 95% CI on the second line. Bold: CI excludes 0.

| | AUPRC, training − held-out [95% CI] | | |
|---|---|---|---|
| dataset · model | $\ell_2$ distance | energy distance | silhouette |
| *Shi* | | | |
| gpAE–NB | −0.025<br>[−0.069, +0.020] | −0.026<br>[−0.071, +0.018] | +0.019<br>[−0.024, +0.063] |
| gpAE–CRPS | −0.004<br>[−0.048, +0.040] | −0.021<br>[−0.066, +0.023] | −0.022<br>[−0.066, +0.022] |
| *Santinha* | | | |
| gpAE–NB | +0.023<br>[−0.050, +0.122] | +0.015<br>[−0.071, +0.114] | +0.055<br>[0.000, +0.148] |
| gpAE–CRPS | +0.071<br>[0.000, +0.213] | +0.070<br>[0.000, +0.212] | +0.003<br>[−0.043, +0.044] |
| *Frangieh* | | | |
| gpAE–NB | +0.020<br>[−0.065, +0.100] | +0.054<br>[−0.029, +0.136] | **+0.190**<br>[+0.105, +0.271] |
| NB–VAE | +0.010<br>[−0.064, +0.084] | +0.027<br>[−0.046, +0.103] | +0.035<br>[−0.049, +0.114] |
| gpAE–CRPS | **+0.110**<br>[+0.019, +0.189] | **+0.113**<br>[+0.031, +0.189] | +0.011<br>[−0.064, +0.088] |
| CRPS | +0.023<br>[−0.052, +0.098] | +0.048<br>[−0.032, +0.127] | +0.025<br>[−0.057, +0.104] |
| *Replogle essential* | | | |
| gpAE–NB | −0.001<br>[−0.003, +0.002] | 0.000<br>[−0.003, +0.002] | **+0.007**<br>[+0.001, +0.014] |
| gpAE–CRPS | −0.002<br>[−0.004, 0.000] | −0.001<br>[−0.004, +0.001] | +0.004<br>[−0.001, +0.010] |
| *Replogle genome-wide* | | | |
| gpAE–NB | **−0.009**<br>[−0.016, −0.002] | 0.000<br>[−0.006, +0.006] | +0.004<br>[−0.008, +0.016] |
| gpAE–CRPS | −0.001<br>[−0.006, +0.005] | −0.001<br>[−0.007, +0.005] | 0.000<br>[−0.009, +0.009] |

**Supplementary Table 8. Label coupling: on Shi and, for gpAE–CRPS, on Replogle genome-wide, gpAE's lead over its unweighted counterpart holds on cells that did not contribute to the labels.** AUPRC drop: AUPRC on the label half minus that on the independent half. Extra drop for gpAE: gpAE's drop minus its counterpart's drop, which would be positive if gpAE's weights had absorbed the fluctuations behind the labels. AUPRC, mean of five seeds; 95% CIs from a two-level bootstrap over perturbation tests (stratified by label) and seeds (B = 1,000).

| | | AUPRC drop | | Extra drop for gpAE | gpAE − counterpart on the |
|---|---|---|---|---|---|
| Statistic | Comparison | gpAE | counterpart | [95% CI] | independent half [95% CI] |
| *Shi* | | | | | |
| $\ell_2$ distance | gpAE–NB vs NB–VAE | 0.154 | 0.145 | +0.010 [−0.012, +0.032] | +0.041 [+0.021, +0.063] |
| | gpAE–CRPS vs CRPS | 0.135 | 0.161 | −0.026 [−0.061, +0.008] | +0.138 [+0.102, +0.176] |
| energy distance | gpAE–NB vs NB–VAE | 0.143 | 0.134 | +0.009 [−0.015, +0.034] | +0.037 [+0.016, +0.057] |
| | gpAE–CRPS vs CRPS | 0.133 | 0.158 | −0.025 [−0.059, +0.009] | +0.138 [+0.100, +0.176] |
| silhouette | gpAE–NB vs NB–VAE | 0.095 | 0.078 | +0.017 [−0.007, +0.045] | +0.058 [+0.034, +0.081] |
| | gpAE–CRPS vs CRPS | 0.058 | 0.051 | +0.007 [−0.029, +0.043] | +0.174 [+0.136, +0.212] |
| *Replogle genome-wide* | | | | | |
| $\ell_2$ distance | gpAE–NB vs NB–VAE | 0.045 | 0.051 | −0.006 [−0.015, +0.001] | 0.000 [−0.007, +0.006] |
| | gpAE–CRPS vs CRPS | 0.054 | 0.056 | −0.002 [−0.007, +0.003] | +0.032 [+0.027, +0.037] |
| energy distance | gpAE–NB vs NB–VAE | 0.054 | 0.054 | 0.000 [−0.005, +0.004] | +0.007 [+0.004, +0.010] |
| | gpAE–CRPS vs CRPS | 0.052 | 0.056 | −0.004 [−0.010, +0.001] | +0.032 [+0.026, +0.037] |
| silhouette | gpAE–NB vs NB–VAE | 0.036 | 0.035 | +0.001 [−0.003, +0.005] | −0.014 [−0.032, +0.002] |
| | gpAE–CRPS vs CRPS | 0.037 | 0.033 | +0.004 [−0.002, +0.009] | +0.027 [+0.023, +0.032] |

**Supplementary Table 9. Latent-space separation under a held-out control null, all perturbations pooled.** As Supplementary Table 4, but each perturbation's statistic is calibrated against null groups of held-out control cells instead of the guide-pool null. Shi, Frangieh, Replogle essential and Replogle genome-wide; mean ± s.d. over five training seeds; PCA: one fit; –, not available. Bold: highest value in the column. † Frangieh, gpAE–NB, silhouette: partly in-sample (Supplementary Table 7).

| | Shi | | | Frangieh | | | Replogle essential | | | Replogle genome-wide | | |
|---|---|---|---|---|---|---|---|---|---|---|---|---|
| positives | 372 | | | 102 | | | 1,197 | | | 4,095 | | |
| negatives | 4,921 | | | 528 | | | 408 | | | 4,821 | | |
| chance | 0.070 | | | 0.162 | | | 0.746 | | | 0.459 | | |
| AUPRC | $\ell_2$ | energy | silhouette | $\ell_2$ | energy | silhouette | $\ell_2$ | energy | silhouette | $\ell_2$ | energy | silhouette |
| gpAE–NB | **0.90 ± 0.01** | **0.87 ± 0.01** | **0.69 ± 0.01** | **0.89 ± 0.01** | **0.87 ± 0.01** | **0.75**† **± 0.01** | 0.99 ± 0.00 | 0.993 ± 0.000 | 0.96 ± 0.00 | 0.94 ± 0.01 | 0.941 ± 0.001 | 0.77 ± 0.01 |
| gpAE–CRPS | 0.89 ± 0.00 | 0.86 ± 0.01 | 0.63 ± 0.00 | 0.85 ± 0.00 | 0.80 ± 0.01 | 0.52 ± 0.01 | **1.00 ± 0.00** | **0.995 ± 0.000** | **0.97 ± 0.00** | **0.96 ± 0.00** | **0.943 ± 0.001** | **0.84 ± 0.00** |
| NB–VAE | 0.88 ± 0.00 | 0.84 ± 0.01 | 0.63 ± 0.01 | 0.84 ± 0.01 | 0.82 ± 0.01 | 0.48 ± 0.01 | 0.99 ± 0.00 | 0.992 ± 0.000 | 0.95 ± 0.00 | 0.94 ± 0.00 | 0.931 ± 0.000 | 0.78 ± 0.01 |
| CRPS | 0.80 ± 0.01 | 0.75 ± 0.01 | 0.47 ± 0.01 | 0.86 ± 0.01 | 0.82 ± 0.01 | 0.49 ± 0.01 | 0.99 ± 0.00 | 0.991 ± 0.000 | 0.96 ± 0.00 | 0.93 ± 0.00 | 0.912 ± 0.002 | 0.81 ± 0.00 |
| MSE-AE | 0.79 ± 0.01 | 0.76 ± 0.02 | 0.45 ± 0.01 | 0.84 ± 0.01 | 0.83 ± 0.01 | 0.41 ± 0.01 | 0.99 ± 0.00 | 0.992 ± 0.000 | 0.96 ± 0.00 | 0.94 ± 0.00 | 0.919 ± 0.003 | 0.81 ± 0.00 |
| scVI–NB | 0.87 ± 0.00 | 0.83 ± 0.00 | 0.60 ± 0.01 | 0.87 ± 0.00 | 0.83 ± 0.01 | 0.50 ± 0.01 | 0.99 ± 0.00 | 0.991 ± 0.000 | 0.96 ± 0.00 | 0.94 ± 0.00 | 0.930 ± 0.003 | 0.78 ± 0.01 |
| scVI–ZINB | 0.87 ± 0.00 | 0.83 ± 0.00 | 0.60 ± 0.01 | 0.87 ± 0.01 | 0.84 ± 0.01 | 0.49 ± 0.01 | 0.99 ± 0.00 | 0.991 ± 0.000 | 0.95 ± 0.00 | 0.93 ± 0.00 | 0.929 ± 0.001 | 0.78 ± 0.00 |
| contrastiveVI | 0.74 ± 0.03 | 0.62 ± 0.09 | 0.49 ± 0.00 | 0.82 ± 0.01 | 0.71 ± 0.02 | 0.47 ± 0.01 | 0.98 ± 0.01 | 0.958 ± 0.006 | 0.96 ± 0.00 | 0.75 ± 0.06 | 0.654 ± 0.056 | 0.78 ± 0.03 |
| contrastiveVI+ | – | – | – | 0.50 ± 0.02 | 0.52 ± 0.03 | 0.44 ± 0.06 | 0.95 ± 0.01 | 0.921 ± 0.043 | 0.93 ± 0.02 | – | – | – |
| PCA | – | – | – | 0.85 | 0.78 | 0.43 | 0.99 | 0.991 | 0.96 | 0.94 | 0.923 | 0.80 |

**Supplementary Table 10. Latent-space separation, labels from Wilcoxon DEGs, all perturbations pooled.** The perturbation-level statistics of Fig. 4a scored against labels that do not use pertscan (positives: perturbations with at least one Wilcoxon DEG in the tested cell type or condition; negatives: those with none), all positives pooled. Shi, Frangieh, Replogle essential and Replogle genome-wide; mean ± s.d. over five training seeds; PCA: one fit. Bold: highest value in the column. † Frangieh, gpAE–NB, silhouette: partly in-sample (Supplementary Table 7).

| | Shi | | | Frangieh | | | Replogle essential | | | Replogle genome-wide | | |
|---|---|---|---|---|---|---|---|---|---|---|---|---|
| positives | 502 | | | 90 | | | 1,261 | | | 4,394 | | |
| negatives | 4,791 | | | 540 | | | 344 | | | 4,522 | | |
| chance | 0.095 | | | 0.143 | | | 0.786 | | | 0.493 | | |
| AUPRC | $\ell_2$ | energy | silhouette | $\ell_2$ | energy | silhouette | $\ell_2$ | energy | silhouette | $\ell_2$ | energy | silhouette |
| gpAE–NB | **0.70 ± 0.00** | **0.678 ± 0.004** | **0.50 ± 0.00** | **0.78 ± 0.01** | **0.78 ± 0.01** | **0.65**† **± 0.01** | **0.983 ± 0.000** | 0.982 ± 0.000 | 0.952 ± 0.003 | 0.88 ± 0.01 | **0.888 ± 0.001** | 0.74 ± 0.01 |
| gpAE–CRPS | 0.69 ± 0.00 | 0.677 ± 0.003 | 0.46 ± 0.00 | 0.76 ± 0.00 | 0.73 ± 0.01 | 0.42 ± 0.01 | **0.983 ± 0.000** | **0.983 ± 0.000** | **0.954 ± 0.000** | **0.90 ± 0.00** | 0.887 ± 0.001 | **0.79 ± 0.00** |
| NB–VAE | 0.67 ± 0.00 | 0.662 ± 0.004 | 0.44 ± 0.01 | 0.75 ± 0.01 | 0.75 ± 0.01 | 0.42 ± 0.01 | 0.981 ± 0.000 | 0.981 ± 0.000 | 0.946 ± 0.002 | 0.88 ± 0.00 | 0.877 ± 0.001 | 0.74 ± 0.00 |
| CRPS | 0.60 ± 0.01 | 0.578 ± 0.008 | 0.33 ± 0.01 | 0.72 ± 0.01 | 0.71 ± 0.00 | 0.41 ± 0.00 | 0.979 ± 0.000 | 0.978 ± 0.000 | 0.950 ± 0.000 | 0.87 ± 0.00 | 0.860 ± 0.003 | 0.77 ± 0.00 |
| MSE-AE | 0.60 ± 0.01 | 0.585 ± 0.009 | 0.33 ± 0.00 | 0.70 ± 0.01 | 0.71 ± 0.01 | 0.36 ± 0.01 | 0.980 ± 0.000 | 0.980 ± 0.000 | 0.948 ± 0.001 | 0.88 ± 0.00 | 0.867 ± 0.004 | 0.76 ± 0.00 |
| scVI–NB | 0.66 ± 0.00 | 0.645 ± 0.005 | 0.41 ± 0.01 | 0.75 ± 0.00 | 0.74 ± 0.01 | 0.42 ± 0.01 | 0.980 ± 0.000 | 0.979 ± 0.000 | 0.950 ± 0.001 | 0.88 ± 0.00 | 0.875 ± 0.002 | 0.74 ± 0.01 |
| scVI–ZINB | 0.66 ± 0.00 | 0.652 ± 0.003 | 0.42 ± 0.01 | 0.74 ± 0.00 | 0.74 ± 0.01 | 0.42 ± 0.01 | 0.980 ± 0.000 | 0.979 ± 0.000 | 0.947 ± 0.001 | 0.87 ± 0.00 | 0.874 ± 0.001 | 0.74 ± 0.00 |
| contrastiveVI | 0.55 ± 0.02 | 0.508 ± 0.050 | 0.35 ± 0.00 | 0.71 ± 0.01 | 0.67 ± 0.01 | 0.40 ± 0.01 | 0.974 ± 0.004 | 0.961 ± 0.005 | 0.949 ± 0.000 | 0.74 ± 0.05 | 0.674 ± 0.053 | 0.75 ± 0.03 |
| contrastiveVI+ | 0.40 ± 0.03 | 0.371 ± 0.040 | 0.37 ± 0.02 | 0.46 ± 0.01 | 0.45 ± 0.01 | 0.39 ± 0.05 | 0.946 ± 0.009 | 0.929 ± 0.031 | 0.936 ± 0.013 | 0.80 ± 0.01 | 0.786 ± 0.017 | 0.78 ± 0.02 |
| PCA | 0.47 | 0.485 | 0.28 | 0.64 | 0.62 | 0.37 | 0.976 | 0.977 | 0.949 | 0.86 | 0.857 | 0.76 |

**Supplementary Table 11. Training budgets and scVI–NB budget checks. (a)** Cell updates of every trained method of the benchmark, in millions. **(b)** scVI–NB at its default number of epochs, with a budget matched to gpAE–NB's cell updates and with early stopping, against gpAE–NB and gpAE–CRPS: AUPRC of the $\ell_2$ distance over all perturbation tests and within the mid and weak tiers, of the energy distance over all tests, and of the silhouette over all tests and within the mid tier (one seed). On Shi, gpAE–NB is a same-seed rerun on the GPU model of the scVI–NB rows (Supplementary Table 6 gives the reference run), and gpAE–CRPS was trained on a different GPU model.

**(a)** What each method trains for

| method | Shi | Santinha | Frangieh | Replogle essential | Replogle genome-wide |
| --- | ---: | ---: | ---: | ---: | ---: |
| gpAE–NB | 13.8 | 27.6 | 27.6 | 20.5 | 13.8 |
| gpAE–CRPS | 13.8 | 27.6 | 27.6 | 20.5 | 13.8 |
| NB–VAE | 13.8 | 27.6 | 27.6 | 20.5 | 13.8 |
| CRPS | 13.8 | 27.6 | 27.6 | 20.5 | 13.8 |
| MSE-AE | 13.8 | 27.6 | 27.6 | 20.5 | 13.8 |
| scVI–NB | 7.4 | 7.2 | 7.2 | 7.1 | 6.8 |
| scVI–ZINB | 7.4 | 7.2 | 7.2 | 7.1 | 6.8 |
| contrastiveVI | 7.4 | 7.2 | 7.2 | 7.1 | 6.8 |
| contrastiveVI+ | 7.4 | 7.2 | 7.2 | 7.1 | 6.8 |

**(b)** scVI–NB budget checks against gpAE–NB and gpAE–CRPS (seed 42)

| | $\ell_2$ distance | | | energy distance | silhouette | |
| --- | --- | --- | --- | --- | --- | --- |
| dataset · run (epochs, cell updates) | all | mid | weak | all | all | mid |
| Shi · gpAE–NB (18.4 epochs, 13.8 M) | 0.914 | 0.881 | 0.703 | 0.872 | 0.650 | 0.437 |
| Shi · gpAE–CRPS (18.4 epochs, 13.8 M) | 0.895 | 0.874 | 0.648 | 0.867 | 0.609 | 0.403 |
| Shi · scVI–NB, default (11 epochs, 7.4 M) | 0.877 | 0.787 | 0.679 | 0.829 | 0.542 | 0.254 |
| Shi · scVI–NB, matched budget (20 epochs, 13.5 M) | 0.879 | 0.810 | 0.667 | 0.849 | 0.585 | 0.324 |
| Shi · scVI–NB, early stopping (400 epochs, 270.2 M) | 0.853 | 0.856 | 0.557 | 0.843 | 0.684 | 0.558 |
| Frangieh · gpAE–NB (247.3 epochs, 27.6 M) | 0.895 | 0.971 | 0.789 | 0.878 | 0.715 | 0.567 |
| Frangieh · gpAE–CRPS (247.3 epochs, 27.6 M) | 0.860 | 0.985 | 0.716 | 0.820 | 0.508 | 0.225 |
| Frangieh · scVI–NB, default (72 epochs, 7.2 M) | 0.869 | 0.964 | 0.728 | 0.827 | 0.482 | 0.237 |
| Frangieh · scVI–NB, matched budget (275 epochs, 27.7 M) | 0.836 | 0.962 | 0.671 | 0.808 | 0.494 | 0.222 |
| Frangieh · scVI–NB, early stopping (400 epochs, 40.2 M) | 0.841 | 0.968 | 0.681 | 0.815 | 0.488 | 0.216 |
| Replogle essential · gpAE–NB (72.8 epochs, 20.5 M) | 0.991 | 0.974 | 0.726 | 0.990 | 0.950 | 0.635 |
| Replogle essential · gpAE–CRPS (72.8 epochs, 20.5 M) | 0.992 | 0.979 | 0.753 | 0.992 | 0.962 | 0.723 |
| Replogle essential · scVI–NB, default (28 epochs, 7.1 M) | 0.989 | 0.964 | 0.691 | 0.989 | 0.948 | 0.632 |
| Replogle essential · scVI–NB, matched budget (81 epochs, 20.5 M) | 0.990 | 0.972 | 0.707 | 0.990 | 0.954 | 0.669 |
| Replogle essential · scVI–NB, early stopping (400 epochs, 101.3 M) | 0.991 | 0.976 | 0.712 | 0.990 | 0.955 | 0.686 |
| Replogle genome-wide · gpAE–NB (7.3 epochs, 13.8 M) | 0.943 | 0.959 | 0.762 | 0.941 | 0.791 | 0.520 |
| Replogle genome-wide · gpAE–CRPS (7.3 epochs, 13.8 M) | 0.955 | 0.974 | 0.821 | 0.941 | 0.836 | 0.676 |
| Replogle genome-wide · scVI–NB, default (4 epochs, 6.8 M) | 0.932 | 0.941 | 0.722 | 0.929 | 0.779 | 0.490 |
| Replogle genome-wide · scVI–NB, matched budget (8 epochs, 13.6 M) | 0.938 | 0.953 | 0.746 | 0.934 | 0.791 | 0.521 |
| Replogle genome-wide · scVI–NB, early stopping (400 epochs, 681.9 M) | 0.935 | 0.968 | 0.743 | 0.926 | 0.810 | 0.633 |

**Supplementary Table 12. Reconstruction fidelity of every method.** Median of five fits (seeds 42, 1, 2, 3, 4), with the range (minimum–maximum) on the second line: per-cell Pearson $r$, mean and median $W_1$, energy distance, Mantel $r$[12], 20-nearest-neighbor (kNN) Jaccard similarity and the intraclass correlation coefficients ICC(3,1)[13] and ICC(A,1)[14], with cells as subjects and each cell's observed and reconstructed mean over its detected genes as the two ratings. **(a)** Shi and Santinha; **(b)** Frangieh and Replogle essential; **(c)** Replogle genome-wide. Bold: best value per dataset and metric (ties at the shown precision). Lower is better for $W_1$ and energy distance; gpAE–CRPS and CRPS reconstructions renormalized to 10,000 counts per cell.

**(a)** Shi and Santinha

| | | per-cell Pearson $r$ | mean $W_1$ | median $W_1$ | energy distance | Mantel $r$ | kNN Jaccard | ICC(3,1) | ICC(A,1) |
|---|---|---|---|---|---|---|---|---|---|
| Shi | gpAE–CRPS | 0.573<br>0.573–0.573 | 0.0089<br>0.0087–0.0094 | 0.0072<br>0.0072–0.0075 | 0.0132<br>0.0121–0.0173 | 0.989<br>0.989–0.990 | 0.479<br>0.475–0.485 | 0.175<br>0.173–0.178 | 0.042<br>0.041–0.042 |
| | gpAE–NB | 0.577<br>0.577–0.579 | **0.0085**<br>0.0081–0.0094 | **0.0064**<br>0.0061–0.0071 | 0.0297<br>0.0235–0.0332 | 0.990<br>0.990–0.991 | 0.568<br>0.562–0.572 | 0.183<br>0.179–0.186 | 0.044<br>0.042–0.044 |
| | CRPS | 0.572<br>0.572–0.573 | 0.0091<br>0.0087–0.0094 | 0.0075<br>0.0073–0.0077 | **0.0118**<br>0.0110–0.0154 | **0.993**<br>0.993–0.993 | 0.530<br>0.525–0.532 | 0.179<br>0.177–0.182 | 0.043<br>0.042–0.043 |
| | NB–VAE | 0.581<br>0.580–0.581 | **0.0085**<br>0.0082–0.0085 | 0.0066<br>0.0065–0.0066 | 0.0161<br>0.0149–0.0162 | 0.992<br>0.992–0.993 | 0.601<br>0.596–0.606 | **0.190**<br>0.188–0.190 | **0.046**<br>0.046–0.046 |
| | scVI–NB | 0.577<br>0.577–0.579 | 0.0086<br>0.0085–0.0087 | 0.0066<br>0.0065–0.0067 | 0.0167<br>0.0158–0.0184 | 0.992<br>0.992–0.992 | 0.601<br>0.595–0.607 | 0.180<br>0.179–0.187 | 0.044<br>0.043–0.045 |
| | scVI–ZINB | 0.575<br>0.574–0.578 | 0.0093<br>0.0090–0.0096 | 0.0070<br>0.0070–0.0072 | 0.0224<br>0.0203–0.0257 | 0.992<br>0.992–0.992 | **0.604**<br>0.601–0.606 | 0.177<br>0.170–0.183 | 0.043<br>0.041–0.044 |
| | contrastiveVI | 0.569<br>0.567–0.572 | 0.0126<br>0.0117–0.0132 | 0.0095<br>0.0090–0.0105 | 0.112<br>0.106–0.112 | 0.991<br>0.991–0.992 | 0.582<br>0.581–0.584 | 0.153<br>0.148–0.161 | 0.038<br>0.037–0.040 |
| | contrastiveVI+ | 0.566<br>0.566–0.567 | 0.0111<br>0.0107–0.0115 | 0.0085<br>0.0084–0.0086 | 0.0956<br>0.0889–0.101 | 0.989<br>0.989–0.989 | 0.547<br>0.545–0.557 | 0.150<br>0.148–0.150 | 0.036<br>0.036–0.037 |
| | MSE-AE | **0.736**<br>0.732–0.740 | 0.2090<br>0.2088–0.2099 | 0.2306<br>0.2304–0.2320 | 8.26<br>8.12–8.57 | 0.686<br>0.684–0.687 | 0.015<br>0.014–0.015 | 0.183<br>0.182–0.186 | 0.042<br>0.039–0.042 |
| Santinha | gpAE–CRPS | 0.727<br>0.726–0.727 | 0.0121<br>0.0117–0.0127 | 0.0100<br>0.0095–0.0103 | 0.0132<br>0.0125–0.0168 | 0.978<br>0.978–0.979 | 0.516<br>0.515–0.528 | 0.441<br>0.436–0.444 | 0.083<br>0.082–0.083 |
| | gpAE–NB | 0.723<br>0.723–0.724 | 0.0135<br>0.0134–0.0141 | 0.0089<br>0.0088–0.0095 | 0.0253<br>0.0226–0.0298 | 0.974<br>0.973–0.975 | 0.500<br>0.475–0.507 | 0.450<br>0.438–0.455 | 0.085<br>0.083–0.086 |
| | CRPS | 0.732<br>0.731–0.732 | **0.0111**<br>0.0108–0.0112 | 0.0088<br>0.0086–0.0089 | **0.0122**<br>0.0113–0.0123 | **0.989**<br>0.989–0.989 | **0.611**<br>0.599–0.613 | 0.453<br>0.449–0.458 | 0.087<br>0.087–0.088 |
| | NB–VAE | 0.737<br>0.735–0.737 | **0.0111**<br>0.0107–0.0115 | **0.0079**<br>0.0077–0.0083 | 0.0137<br>0.0116–0.0141 | 0.984<br>0.983–0.984 | 0.599<br>0.592–0.602 | **0.472**<br>0.463–0.494 | 0.092<br>0.091–0.098 |
| | scVI–NB | 0.735<br>0.734–0.738 | 0.0129<br>0.0125–0.0140 | 0.0089<br>0.0087–0.0105 | 0.0229<br>0.0200–0.0306 | 0.981<br>0.980–0.981 | 0.579<br>0.572–0.583 | 0.457<br>0.440–0.468 | 0.088<br>0.087–0.091 |
| | scVI–ZINB | 0.733<br>0.731–0.733 | 0.0126<br>0.0122–0.0129 | 0.0094<br>0.0092–0.0097 | 0.0245<br>0.0221–0.0281 | 0.982<br>0.982–0.984 | 0.579<br>0.566–0.588 | 0.468<br>0.429–0.473 | 0.092<br>0.085–0.093 |
| | contrastiveVI | 0.722<br>0.720–0.723 | 0.0194<br>0.0190–0.0206 | 0.0128<br>0.0125–0.0144 | 0.148<br>0.143–0.151 | 0.968<br>0.966–0.970 | 0.493<br>0.488–0.514 | 0.459<br>0.443–0.476 | **0.103**<br>0.099–0.105 |
| | contrastiveVI+ | 0.717<br>0.715–0.717 | 0.0200<br>0.0198–0.0224 | 0.0136<br>0.0133–0.0161 | 0.149<br>0.146–0.165 | 0.967<br>0.966–0.968 | 0.471<br>0.468–0.479 | 0.436<br>0.429–0.446 | 0.097<br>0.096–0.100 |
| | MSE-AE | **0.862**<br>0.861–0.863 | 0.2317<br>0.2311–0.2322 | 0.2438<br>0.2433–0.2440 | 4.25<br>4.15–4.34 | 0.832<br>0.829–0.833 | 0.037<br>0.036–0.037 | 0.463<br>0.460–0.472 | 0.089<br>0.087–0.093 |

**Supplementary Table 12. Reconstruction fidelity of every method (continued).**

**(b)** Frangieh and Replogle essential

| | | per-cell Pearson $r$ | mean $W_1$ | median $W_1$ | energy distance | Mantel $r$ | kNN Jaccard | ICC(3,1) | ICC(A,1) |
|---|---|---|---|---|---|---|---|---|---|
| Frangieh | gpAE–CRPS | 0.745<br>0.744–0.746 | 0.0087<br>0.0085–0.0094 | 0.0059<br>0.0058–0.0063 | 0.0176<br>0.0143–0.0220 | 0.978<br>0.977–0.978 | 0.355<br>0.352–0.363 | 0.375<br>0.371–0.381 | 0.117<br>0.116–0.119 |
| | gpAE–NB | 0.747<br>0.746–0.748 | 0.0081<br>0.0079–0.0089 | **0.0056**<br>0.0053–0.0065 | 0.0174<br>0.0161–0.0215 | 0.978<br>0.978–0.979 | 0.400<br>0.389–0.426 | 0.380<br>0.374–0.386 | 0.119<br>0.116–0.120 |
| | CRPS | 0.749<br>0.748–0.750 | 0.0079<br>0.0077–0.0082 | **0.0056**<br>0.0055–0.0058 | **0.0106**<br>0.0094–0.0127 | **0.991**<br>0.991–0.992 | 0.490<br>0.487–0.491 | 0.393<br>0.392–0.399 | 0.125<br>0.125–0.127 |
| | NB–VAE | 0.752<br>0.751–0.753 | **0.0078**<br>0.0073–0.0083 | **0.0056**<br>0.0053–0.0059 | 0.0133<br>0.0092–0.0153 | 0.989<br>0.989–0.990 | **0.542**<br>0.528–0.554 | 0.393<br>0.384–0.396 | 0.127<br>0.125–0.128 |
| | scVI–NB | 0.751<br>0.749–0.752 | 0.0091<br>0.0090–0.0103 | 0.0060<br>0.0060–0.0070 | 0.0240<br>0.0224–0.0314 | 0.988<br>0.988–0.989 | 0.525<br>0.524–0.531 | 0.385<br>0.382–0.390 | 0.124<br>0.124–0.125 |
| | scVI–ZINB | 0.750<br>0.747–0.751 | 0.0097<br>0.0092–0.0109 | 0.0063<br>0.0062–0.0071 | 0.0289<br>0.0236–0.0392 | 0.988<br>0.988–0.989 | 0.520<br>0.509–0.529 | 0.381<br>0.381–0.385 | 0.123<br>0.121–0.126 |
| | contrastiveVI | 0.736<br>0.736–0.738 | 0.0191<br>0.0179–0.0195 | 0.0121<br>0.0114–0.0126 | 0.205<br>0.192–0.226 | 0.982<br>0.981–0.984 | 0.424<br>0.400–0.437 | 0.364<br>0.361–0.366 | 0.123<br>0.123–0.124 |
| | contrastiveVI+ | 0.733<br>0.732–0.734 | 0.0143<br>0.0129–0.0146 | 0.0092<br>0.0083–0.0102 | 0.130<br>0.125–0.168 | 0.979<br>0.978–0.979 | 0.382<br>0.370–0.398 | 0.353<br>0.352–0.358 | 0.117<br>0.116–0.118 |
| | MSE-AE | **0.864**<br>0.861–0.866 | 0.2020<br>0.2014–0.2026 | 0.1990<br>0.1982–0.1992 | 7.97<br>7.84–8.41 | 0.603<br>0.599–0.605 | 0.018<br>0.018–0.018 | **0.411**<br>0.406–0.415 | **0.128**<br>0.123–0.129 |
| Replogle essential | gpAE–CRPS | 0.755<br>0.754–0.756 | 0.0091<br>0.0090–0.0091 | 0.0068<br>0.0068–0.0069 | 0.0127<br>0.0124–0.0145 | 0.989<br>0.989–0.989 | 0.531<br>0.518–0.533 | 0.390<br>0.387–0.391 | 0.091<br>0.090–0.092 |
| | gpAE–NB | 0.757<br>0.756–0.758 | 0.0088<br>0.0083–0.0103 | **0.0063**<br>0.0060–0.0083 | 0.0186<br>0.0152–0.0418 | 0.988<br>0.988–0.989 | **0.598**<br>0.594–0.601 | 0.402<br>0.394–0.420 | 0.095<br>0.095–0.098 |
| | CRPS | 0.752<br>0.750–0.753 | 0.0090<br>0.0088–0.0091 | 0.0070<br>0.0069–0.0070 | **0.0115**<br>0.0103–0.0130 | **0.990**<br>0.990–0.990 | 0.526<br>0.506–0.533 | 0.389<br>0.386–0.391 | 0.091<br>0.090–0.091 |
| | NB–VAE | 0.756<br>0.756–0.758 | **0.0081**<br>0.0081–0.0090 | **0.0063**<br>0.0062–0.0067 | 0.0121<br>0.0119–0.0177 | 0.989<br>0.988–0.990 | **0.598**<br>0.576–0.606 | **0.407**<br>0.395–0.412 | **0.097**<br>0.095–0.098 |
| | scVI–NB | 0.755<br>0.754–0.756 | 0.0094<br>0.0092–0.0101 | 0.0068<br>0.0066–0.0073 | 0.0217<br>0.0198–0.0271 | 0.988<br>0.987–0.989 | 0.589<br>0.586–0.595 | 0.401<br>0.392–0.411 | 0.096<br>0.093–0.098 |
| | scVI–ZINB | 0.754<br>0.753–0.755 | 0.0102<br>0.0097–0.0110 | 0.0073<br>0.0071–0.0080 | 0.0269<br>0.0222–0.0310 | 0.988<br>0.988–0.989 | 0.590<br>0.568–0.595 | 0.393<br>0.383–0.407 | 0.094<br>0.091–0.096 |
| | contrastiveVI | 0.746<br>0.742–0.746 | 0.0171<br>0.0162–0.0202 | 0.0125<br>0.0122–0.0162 | 0.0763<br>0.0597–0.112 | 0.985<br>0.983–0.986 | 0.569<br>0.541–0.578 | 0.358<br>0.349–0.368 | 0.085<br>0.085–0.089 |
| | contrastiveVI+ | 0.745<br>0.743–0.746 | 0.0133<br>0.0125–0.0145 | 0.0089<br>0.0085–0.0105 | 0.0415<br>0.0351–0.0464 | 0.979<br>0.977–0.981 | 0.520<br>0.510–0.527 | 0.358<br>0.351–0.363 | 0.084<br>0.083–0.085 |
| | MSE-AE | **0.866**<br>0.857–0.870 | 0.2348<br>0.2325–0.2358 | 0.2467<br>0.2449–0.2474 | 10.20<br>9.68–10.93 | 0.659<br>0.656–0.666 | 0.006<br>0.006–0.006 | 0.398<br>0.388–0.406 | 0.089<br>0.087–0.095 |

**Supplementary Table 12. Reconstruction fidelity of every method (continued).** –, not reconstructed: contrastiveVI and contrastiveVI+ on Replogle genome-wide (reconstructions there cover the gpAE models, NB–VAE, CRPS, scVI and MSE-AE).

**(c)** Replogle genome-wide

| | | per-cell Pearson $r$ | mean $W_1$ | median $W_1$ | energy distance | Mantel $r$ | kNN Jaccard | ICC(3,1) | ICC(A,1) |
|---|---|---|---|---|---|---|---|---|---|
| Replogle genome-wide | gpAE–CRPS | 0.743<br>0.742–0.743 | 0.0089<br>0.0089–0.0093 | **0.0069**<br>0.0067–0.0070 | 0.0103<br>0.0095–0.0127 | 0.989<br>0.989–0.990 | 0.487<br>0.481–0.498 | 0.326<br>0.326–0.329 | 0.095<br>0.095–0.096 |
| | gpAE–NB | 0.747<br>0.745–0.748 | 0.0139<br>0.0114–0.0141 | 0.0115<br>0.0092–0.0118 | 0.0739<br>0.0621–0.0761 | 0.987<br>0.986–0.988 | 0.530<br>0.522–0.538 | 0.327<br>0.321–0.332 | 0.094<br>0.092–0.095 |
| | CRPS | 0.738<br>0.737–0.739 | **0.0088**<br>0.0087–0.0090 | 0.0070<br>0.0068–0.0071 | **0.0087**<br>0.0075–0.0091 | **0.991**<br>0.991–0.991 | 0.484<br>0.482–0.491 | 0.315<br>0.311–0.315 | 0.090<br>0.090–0.091 |
| | NB–VAE | 0.745<br>0.743–0.746 | 0.0095<br>0.0089–0.0098 | 0.0071<br>0.0068–0.0076 | 0.0171<br>0.0141–0.0185 | 0.990<br>0.989–0.991 | **0.590**<br>0.575–0.597 | 0.328<br>0.320–0.333 | 0.096<br>0.095–0.097 |
| | scVI–NB | 0.744<br>0.741–0.745 | 0.0104<br>0.0099–0.0107 | 0.0075<br>0.0071–0.0077 | 0.0228<br>0.0223–0.0271 | 0.990<br>0.989–0.990 | 0.584<br>0.575–0.596 | 0.330<br>0.317–0.335 | **0.097**<br>0.095–0.098 |
| | scVI–ZINB | 0.744<br>0.740–0.745 | 0.0111<br>0.0108–0.0113 | 0.0081<br>0.0079–0.0084 | 0.0281<br>0.0245–0.0293 | 0.990<br>0.990–0.990 | 0.576<br>0.568–0.593 | 0.328<br>0.317–0.330 | 0.096<br>0.095–0.097 |
| | contrastiveVI | – | – | – | – | – | – | – | – |
| | contrastiveVI+ | – | – | – | – | – | – | – | – |
| | MSE-AE | **0.864**<br>0.859–0.867 | 0.2593<br>0.2582–0.2609 | 0.2659<br>0.2646–0.2668 | 11.64<br>11.26–12.26 | 0.529<br>0.523–0.544 | 0.004<br>0.004–0.004 | **0.332**<br>0.326–0.336 | 0.093<br>0.089–0.095 |

**Supplementary Table 13. Reconstruction: how often CRPS or gpAE–CRPS is better.** Cross-seed fit pairs (of $25 = 5 \times 5$ seeds) in which the reconstruction of CRPS or gpAE–CRPS (draws renormalized to 10,000 counts per cell) is better than the model it is compared with, per metric and dataset: higher Pearson $r$ and Mantel $r$; lower mean $W_1$, zero-fraction error and energy distance. Matched likelihood: same architecture and training, mainly the likelihood differs. External baselines: architecture, capacity and training differ, so these comparisons are not likelihood tests.

| contrast | metric | Shi | Santinha | Frangieh | Replogle essential | Replogle genome-wide |
|---|---|---|---|---|---|---|
| *Matched likelihood: same architecture and training* | | | | | | |
| | Pearson $r$ | 0 | 0 | 0 | 0 | 0 |
| | mean $W_1$ | 0 | 13 | 10 | 4 | 23 |
| CRPS vs NB–VAE | zero fraction | 25 | 25 | 25 | 25 | 25 |
| | energy distance | 24 | 21 | 18 | 19 | 25 |
| | Mantel $r$ | 25 | 25 | 25 | 25 | 25 |
| | Pearson $r$ | 0 | 25 | 0 | 1 | 0 |
| | mean $W_1$ | 5 | 25 | 4 | 6 | 25 |
| gpAE–CRPS vs gpAE–NB | zero fraction | 23 | 25 | 19 | 25 | 25 |
| | energy distance | 25 | 25 | 13 | 25 | 25 |
| | Mantel $r$ | 0 | 25 | 0 | 25 | 25 |
| *External baselines: architecture, capacity and training differ* | | | | | | |
| | Pearson $r$ | 0 | 0 | 5 | 0 | 0 |
| | mean $W_1$ | 1 | 25 | 25 | 25 | 25 |
| CRPS vs scVI–NB | zero fraction | 24 | 25 | 25 | 25 | 25 |
| | energy distance | 25 | 25 | 25 | 25 | 25 |
| | Mantel $r$ | 25 | 25 | 25 | 25 | 25 |
| | Pearson $r$ | 0 | 5 | 7 | 0 | 0 |
| | mean $W_1$ | 19 | 25 | 25 | 25 | 25 |
| CRPS vs scVI–ZINB | zero fraction | 25 | 25 | 25 | 25 | 25 |
| | energy distance | 25 | 25 | 25 | 25 | 25 |
| | Mantel $r$ | 25 | 25 | 25 | 25 | 25 |
| | Pearson $r$ | 0 | 0 | 0 | 17 | 10 |
| | mean $W_1$ | 0 | 23 | 21 | 25 | 25 |
| gpAE–CRPS vs scVI–NB | zero fraction | 24 | 25 | 25 | 25 | 25 |
| | energy distance | 21 | 25 | 25 | 25 | 25 |
| | Mantel $r$ | 0 | 0 | 0 | 25 | 7 |
| | Pearson $r$ | 0 | 0 | 0 | 18 | 6 |
| | mean $W_1$ | 21 | 21 | 24 | 25 | 25 |
| gpAE–CRPS vs scVI–ZINB | zero fraction | 25 | 25 | 25 | 25 | 25 |
| | energy distance | 25 | 25 | 25 | 25 | 25 |
| | Mantel $r$ | 0 | 0 | 0 | 22 | 1 |

**Supplementary Table 14. Perturbation labels and sample covariates on Shi. (a)** the concentration of each perturbation's cells over animals, libraries and batches, against pertscan's permutation null; **(b)** pertscan with the permutation restricted to cells of the same animal; **(c)** the replication of pertscan-only calls in the same gene's other cell types, before and after adjusting for animal, library and batch concentration. **(a)** For each perturbation, the concentration of its cells over a covariate's levels (chi-square statistic against the cell type's pool), standardized against 999 draws from pertscan's permutation null; $z$ near 0 means spread like a random draw of the same size. Effective levels: inverse Simpson index (mean over perturbations). Shi, all perturbations tested. **(b)** pertscan run twice on TH Prkcd Grin2c Glut with identical settings (target gene excluded, 1,000 permutations), once with the permutation restricted to cells of the same animal (pertscan's blocking option), so that every null group keeps the observed group's per-animal composition. True-negative perturbations: the safe-targeting guides. **(c)** Replication of each pertscan-only call (called by pertscan, not by the E-test) in the same gene's arms in the two other cell types (cells never used in the call), as a percentile rank among uncalled arms; ordinary least squares on the arm-level percentile ranks; category: the arm's detection category (pertscan only, both tests or neither).

**(a)** Are a perturbation's cells concentrated in some animals, libraries or batches?

| cell type · covariate (levels) | perturbations | median $z$ | share $z > 2$ | effective levels, observed | effective levels, expected |
| --- | --- | --- | --- | --- | --- |
| *L4–5 IT CTX Glut* | | | | | |
| animal (74 levels) | 2,012 | +0.02 | 5.5% | 33.6 | 33.8 |
| library (146 levels) | 2,012 | +0.06 | 6.2% | 49.8 | 50.2 |
| batch (4 levels) | 2,012 | −0.21 | 4.8% | 2.9 | 2.9 |
| *Pvalb Gaba* | | | | | |
| animal (74 levels) | 1,996 | −0.04 | 5.8% | 32.8 | 32.9 |
| library (146 levels) | 1,996 | −0.01 | 5.8% | 47.8 | 48.1 |
| batch (4 levels) | 1,996 | −0.24 | 4.5% | 3.0 | 3.0 |
| *TH Prkcd Grin2c Glut* | | | | | |
| animal (74 levels) | 2,035 | +0.04 | 5.0% | 42.0 | 42.2 |
| library (146 levels) | 2,035 | +0.14 | 6.0% | 64.3 | 64.9 |
| batch (4 levels) | 2,035 | −0.22 | 5.9% | 3.0 | 3.0 |

**(b)** TH Prkcd Grin2c Glut: permutations restricted to within animals

| | global (within cell type) | within animal |
| --- | --- | --- |
| perturbations tested | 2,035 | 2,035 |
| calls at $q < 0.05$ | 293 | 294 |
| calls shared | 291 (99.3%) | |
| $z$ correlation (Pearson) | 0.9991 | |
| true-negative perturbations called | 1 of 94 | 1 of 94 |

**(c)** Do pertscan-only calls replicate in the same gene's other cell types?

| model of the replication percentile rank | pertscan-only coefficient | 95% CI |
| --- | --- | --- |
| category + log cells + cell type | 0.303 | [0.267, 0.339] |
| + animal / library / batch concentration | 0.303 | [0.266, 0.339] |
